# Physiological state-dependent spatial organization of Rho in *Escherichia coli*

**DOI:** 10.64898/2026.12.18.775077

**Authors:** Abhijeet Behera, Ranjan Sen

**Author notes:** Deceased (Ranjan Sen).

## Abstract

Rho is an essential bacterial ATP-dependent RNA helicase that terminates transcription and contributes to transcriptional quality control and genome stability. Although these functions depend on access to RNA, how Rho is spatially organized within bacterial cells and whether its distribution responds to physiological changes remain poorly understood. Here, we investigate the intracellular distribution of functional mCherry-Rho in *Escherichia coli* using structured illumination microscopy (SIM), examining its spatial relationship with the nucleoid and three RNA-associated factors: NusG, ribosomes, and RNase E. During exponential growth, Rho forms discrete patches with partial spatial overlap with the nucleoid, NusG, and ribosomes. In stationary phase, Rho, NusG, and ribosomes localize predominantly towards the cell periphery, forming a ring-like pattern around the compact nucleoid. Rifampicin-induced nucleoid decondensation is accompanied by a broader redistribution of these factors. In contrast, chloramphenicol treatment shifts ribosomes towards the cell periphery, whereas Rho and NusG remain enriched over the compact nucleoid. This arrangement may allow Rho access to transcripts that are less protected by translating ribosomes. Inhibition of Rho ATPase activity with bicyclomycin also alters its spatial relationship with the nucleoid. Rho remains largely spatially distinct from membrane-anchored RNase E, whereas removal of the RNase E membrane-targeting sequence increases their spatial overlap. Overall, our results show that Rho distribution is not static but varies with the physiological state of the cell. They provide a spatial perspective for understanding how the organization of RNA-associated factors may influence Rho access to its substrates and its role in bacterial RNA metabolism.

## Introduction

Rho is a homohexameric, ATP-dependent RNA helicase that terminates bacterial transcription by dislodging the transcription elongation complex (EC) (1–3). Termination begins when Rho captures nascent RNA through its primary binding sites in the N-terminal domains (4). The RNA is subsequently engaged by the secondary binding sites within the central channel, stimulating ATPase activity and enabling Rho to translocate along the RNA towards the transcribing RNA polymerase (RNAP), ultimately leading to transcription termination (5). In addition to its translocation activity, Rho can unwind RNA secondary structures encountered during movement along the transcript (6). Rho recognizes RNA largely through its structural and sequence characteristics rather than a strict sequence-specific signal, with a preference for accessible, C-rich and G-poor regions (1). This broad RNA recognition enables Rho to regulate transcription across diverse genomic regions and contributes to its involvement in several cellular processes. These include suppression of pervasive and antisense transcription, prevention of R-loop accumulation, maintenance of genome integrity, transcriptional responses to DNA damage and cold stress, and regulation of riboswitch-dependent gene expression (7–15). Rho also functions as an RNA:DNA hybrid helicase *in vivo*, contributing to the removal of potentially harmful RNA:DNA structures (16). Rho is essential in several bacterial species, including *Escherichia coli*, *Micrococcus luteus* and *Caulobacter crescentus* (7, 17, 18), and its ATPase activity is specifically inhibited by the antibiotic bicyclomycin (19). The importance of Rho for bacterial viability is further illustrated by the rapid loss of viability following its depletion in *Mycobacterium tuberculosis* (20).

Given its broad RNA recognition properties, Rho activity must be regulated to prevent premature termination at inappropriate sites. In addition to autoregulation of *rho* expression, which controls intracellular Rho abundance (21), access to nascent RNA represents an important determinant of Rho-dependent termination. During coupled transcription and translation, translating ribosomes can protect nascent transcripts from Rho loading (22, 23). Conversely, disruptions in transcription-translation coordination, small regulatory RNAs, and changes in intracellular nucleotide levels during stress can influence RNA accessibility and Rho activity (3, 24–26). Thus, the availability of RNA substrates is closely linked to the physiological state of the cell. However, RNA accessibility is not determined solely by molecular interactions along individual transcripts; it may also be influenced by the spatial organization of the cellular machinery involved in transcription, translation and RNA metabolism. Whether the intracellular positioning of Rho contributes to this organization remains an important question.

The major cellular components involved in RNA metabolism exhibit distinct spatial distributions in *E. coli*. In growing cells, transcriptionally active RNAP is organized into clusters associated with the nucleoid (27), while the nucleoid and ribosomes display substantial spatial segregation (28). During stationary phase, nucleoid compaction is accompanied by redistribution of ribosomes towards the cell poles and periphery (29). Transcriptional and translational inhibitors can further alter the spatial organization of both the chromosome and ribosomes (30). NusG, a conserved transcription elongation factor, connects the transcription machinery with other cellular processes through its interactions with RNAP, Rho and ribosomal components (31–36). RNase E, the catalytic core of the RNA degradosome, is predominantly associated with the inner membrane through its membrane-targeting sequence (MTS) (37, 38). These spatially distinct RNA-associated components provide a cellular context in which Rho may encounter nascent transcripts and other RNA-processing machineries.

A recent study in *Salmonella* used SIM to examine the spatial relationship between Rho and RNAP, revealing that the two proteins exhibit distinct intracellular distributions during exponential and stationary phases (39). This work established that the spatial organization of Rho can differ from that of the transcription machinery. However, how Rho is spatially organized relative to other components involved in RNA metabolism, including NusG, ribosomes and RNase E, and how these spatial relationships respond to changes in transcription, translation and Rho activity, remain poorly understood. Addressing these questions in *E. coli* helps broaden our understanding of how Rho distribution changes in response to different physiological states.

To address this gap, we investigated the spatial organization of Rho in *E. coli* using structured illumination microscopy (SIM). We visualized a functional N-terminal mCherry-Rho fusion that served as the sole source of Rho in the cell, with free mCherry serving as a reference for the distribution of a fluorescent protein without RNA-associated functions. We examined the spatial relationship of Rho with the nucleoid, NusG, the 30S ribosomal protein S2 (ribosome) and RNase E under different growth conditions. We further investigated how Rho distribution responds to changes in transcription, translation and Rho ATPase activity following treatment with rifampicin, chloramphenicol and bicyclomycin, respectively. By examining these relationships across growth phases and physiological perturbations, we found that Rho undergoes distinct spatial rearrangements in response to changes in cellular physiology, with different patterns of spatial overlap with NusG, ribosomes, and RNase E. These findings provide new insights into the spatial organization of Rho and its relationship with other components of bacterial RNA metabolism.

## Results

### An N-terminal mCherry-Rho fusion supports growth as the sole source of Rho

Because Rho is essential in *E. coli*, we first tested whether the N-terminal mCherry fusion retained sufficient activity to support cell viability and growth. We fused mCherry to Rho through a flexible linker and expressed the fusion from the native *rho* promoter on a low-copy-number plasmid, pRS2482. A plasmid expressing free mCherry from the same promoter, pRS2246, served as the control (Fig. S1A, B). Chromosomal *rho* could be deleted in cells carrying pRS2482, demonstrating that the fusion supports viability. Moreover, cells expressing mCherry-Rho as their sole source of Rho grew similarly to wild-type MG1655 in LB medium (Fig. S1C).

Immunoblotting confirmed the expected sizes of the fusion and control proteins. An anti-mCherry antibody detected a prominent band corresponding to mCherry-Rho (∼74 kDa) in the MG1655 Δ*rho* strain carrying plasmid pRS2482, whereas free mCherry (∼28 kDa) was detected in cells carrying plasmid pRS2246. No detectable free mCherry was observed in the fusion strain (Fig. S1D). An anti-Rho antibody detected native Rho (∼46 kDa) in wild-type MG1655 and in MG1655 carrying pRS2246 strain, which retains chromosomal *rho*. In contrast, the MG1655 Δ*rho* strain carrying pRS2482 showed the ∼74-kDa mCherry-Rho fusion band, with no detectable band corresponding to native Rho. (Fig. S1E). The abundance of the fusion was comparable to that of native Rho in wild-type cells. Together, these results establish that mCherry-Rho is expressed at a level comparable to native Rho and can functionally replace it. We therefore used this fusion for the subsequent localization experiments.

### mCherry-Rho forms patches in exponential-phase cells and a peripheral ring in stationary phase

We first compared the intracellular distribution of mCherry-Rho with that of free mCherry in exponential- and stationary-phase cells. In exponential phase, free mCherry was distributed throughout the cell, whereas mCherry-Rho appeared in discontinuous patches that occupied regions both overlapping and outside the DAPI-stained nucleoid (Fig. 1A, B; upper panels). The normalized longitudinal intensity profiles of the two signals were broadly similar in this growth phase (Fig. 1C, D).

**Figure 1:**
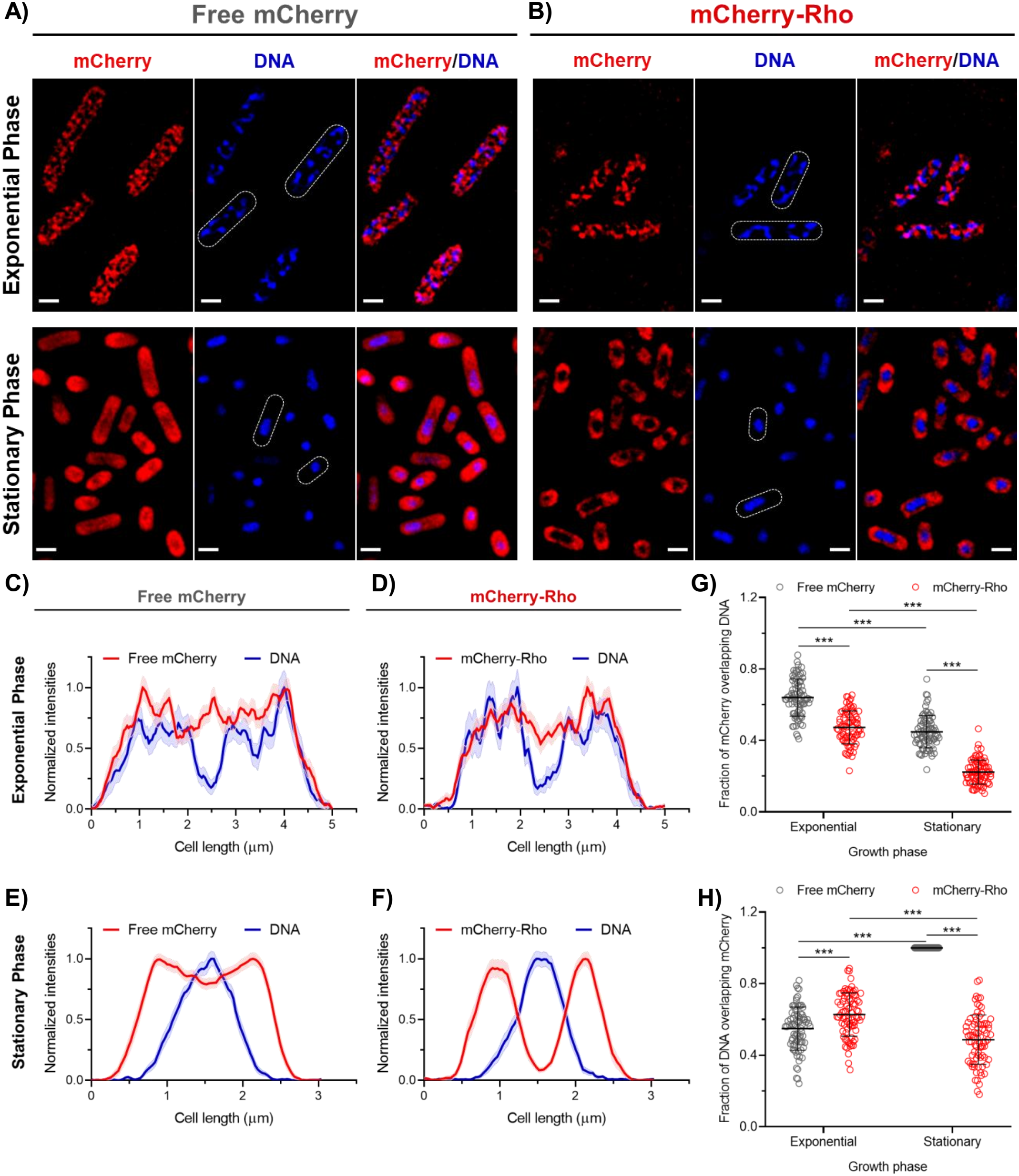
Intracellular distribution of mCherry-Rho relative to the nucleoid during exponential and stationary phases. **(A,B)** Representative structured illumination microscopy (SIM) images of fixed *E. coli* MG1655 cells expressing free mCherry from pRS2246 (A) or mCherry-Rho from pRS2482 in a Δ*rho* background (B), during exponential phase (OD_600_ ∼0.4) or stationary phase (16 h). mCherry fluorescence is shown in red, DAPI-stained DNA in blue, and the merged images are shown alongside. Dotted lines indicate approximate cell boundaries. Scale bars, 1 µm. Display intensity ranges are identical across conditions. **(C-F)** Mean longitudinal fluorescence intensity profiles of mCherry and DAPI in exponential-phase (C, D) and stationary-phase (E, F) cells expressing free mCherry (C, E) or mCherry-Rho (D, F). Profiles were drawn along the cell axis, extended beyond both poles, normalized to their respective maximum intensities, and averaged across cells. Solid lines represent the mean and shaded regions the SEM (N = 40 cells). **(G, H)** Fractions of mCherry signal overlapping with DNA (G) and DNA signal overlapping with mCherry (H). Each dot represents one cell (N = 80); horizontal lines and error bars indicate mean ± SD. ***p < 0.001 (two-tailed Welch’s t-test). The free-mCherry value in stationary phase in (H) is 1 for all cells because the mCherry signal was above background at every DNA-containing pixel. Corresponding Pearson correlation coefficients are presented in Fig. S2.

The distributions differed markedly in stationary phase. Free mCherry remained distributed throughout the cell, including the compact DNA-containing region. In contrast, mCherry-Rho formed a peripheral ring around the DAPI-stained region, with reduced signal over the nucleoid (Fig. 1A, B; lower panels). This pattern was also evident in the longitudinal profiles, with free mCherry showing a broad, relatively uniform signal across the cell, whereas mCherry-Rho displayed two distinct peaks flanking the central DNA-associated signal (Fig. 1E, F).

Quantification of signal overlap supported these observations. A smaller fraction of the mCherry-Rho signal overlapped with DNA than did free mCherry in both growth phases (Fig. 1G). In exponential phase, the fraction of DNA signal overlapping with mCherry-Rho was modestly higher than that overlapping with free mCherry, whereas the opposite pattern was observed in stationary phase (Fig. 1H). Pearson correlation analysis showed values close to zero for both constructs in exponential phase and negative values in stationary phase, with a stronger negative correlation for mCherry-Rho (Fig. S2). Although both constructs showed reduced DNA overlap during stationary phase, the pronounced peripheral ring-like distribution was observed specifically for mCherry-Rho, indicating that this spatial reorganization was associated with the Rho fusion rather than the fluorescent protein alone.

### Transcription, translation and Rho inhibition produce distinct changes in mCherry-Rho distribution

To examine whether Rho distribution responds to inhibition of transcription, translation, or Rho activity, we treated exponentially growing cells for 30 min with rifampicin, chloramphenicol or bicyclomycin, respectively. Free mCherry was examined in parallel as a control (Figs. 2 and S3).

**Figure 2:**
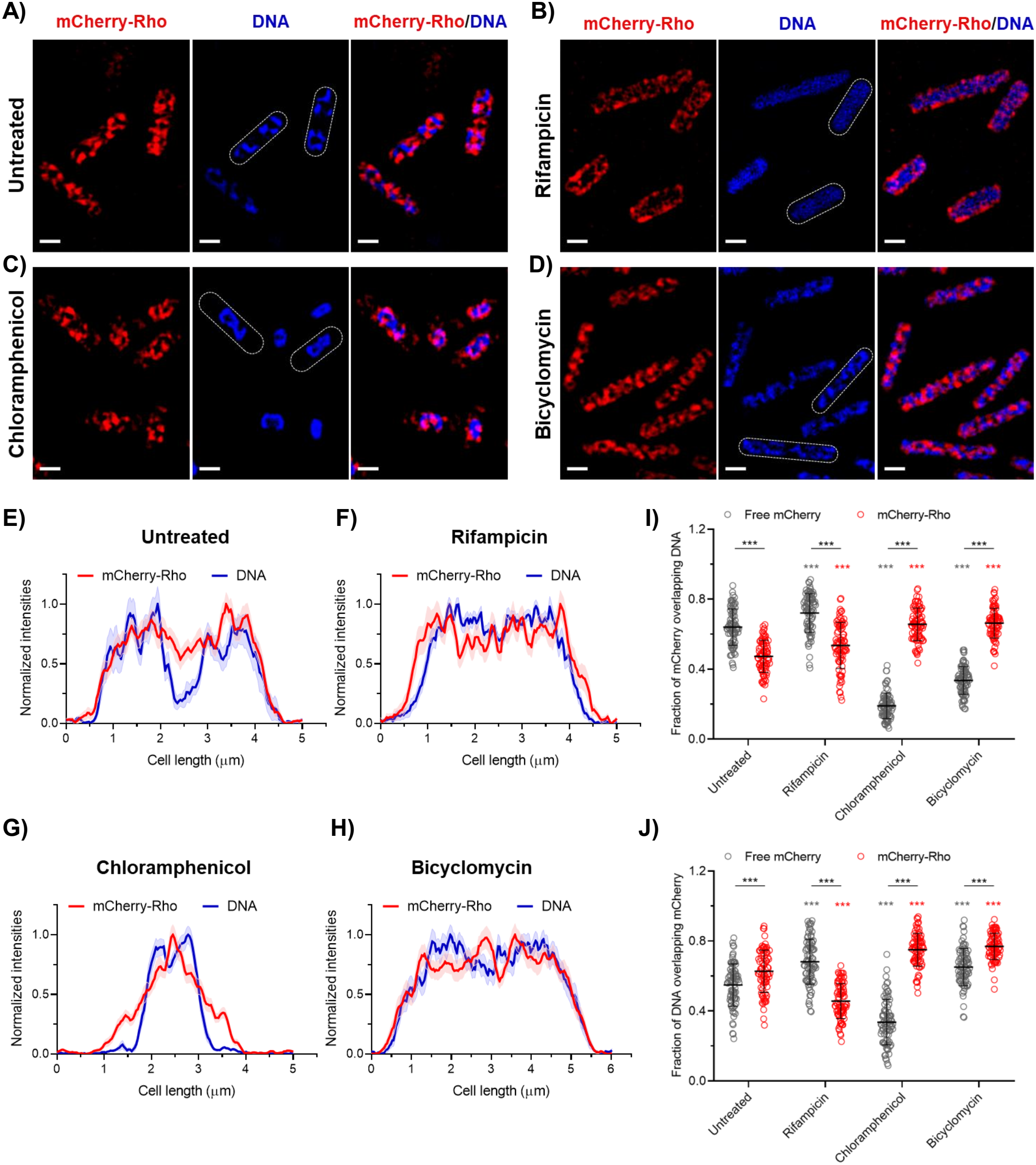
Effects of transcription, translation and Rho ATPase inhibition on the distribution of mCherry-Rho relative to the nucleoid. **(A-D)** Representative SIM images of fixed *E. coli* MG1655 Δ*rho* cells expressing mCherry-Rho from pRS2482 during exponential growth (OD_600_ ∼0.4), either untreated (A) or treated for 30 min at 37 °C with rifampicin (200 µg/ml; B), chloramphenicol (200 µg/ml; C), or bicyclomycin (50 µg/ml; D). mCherry-Rho fluorescence is shown in red, DAPI-stained DNA in blue, and merged images are shown alongside. Dotted lines indicate approximate cell boundaries. Scale bars, 1 µm. Display intensity ranges are identical across conditions. **(E-H)** Mean longitudinal fluorescence intensity profiles of mCherry-Rho and DAPI in untreated (E), rifampicin-treated (F), chloramphenicol-treated (G), and bicyclomycin-treated (H) cells. Solid lines represent the mean and shaded regions the SEM (N = 40 cells). The x-axis in (H) extends to 6 µm to accommodate the increased cell length following bicyclomycin treatment. **(I, J)** Fractions of mCherry signal overlapping with DNA (I) and DNA signal overlapping with mCherry (J), comparing free mCherry (grey) and mCherry-Rho (red). Each dot represents one cell (N = 80); horizontal lines and error bars indicate mean ± SD. Brackets indicate comparisons between free mCherry and mCherry-Rho under the same treatment. Grey and red symbols above the groups indicate comparisons of each treated group with the untreated group of the corresponding construct. ***p < 0.001 (two-tailed Welch’s t-test). Representative images show different fields of view from untreated exponential-phase cells. The corresponding longitudinal profiles, fluorescence-overlap measurements, and Pearson correlation coefficients are based on the same quantitative dataset presented in Fig. 1. Corresponding free-mCherry images and profiles are presented in Fig. S3.

Untreated exponential-phase cells displayed a discontinuous, patch-like distribution of mCherry-Rho, with fluorescence partially overlapping the DAPI-stained nucleoid (Fig. 2A). Although the images shown here represent different fields of view, the quantitative analyses of fluorescence distribution and spatial overlap are based on the same dataset presented in Fig. 1. The corresponding free-mCherry control showed a more diffuse distribution throughout the cell (Fig. S3A). Rifampicin treatment altered the appearance of the DAPI signal, which became more diffuse and distributed across the cell, consistent with nucleoid decondensation. Both mCherry-Rho and free mCherry were broadly distributed through the enlarged cellular volume, and their longitudinal profiles showed broad signals extending across the DAPI-associated region (Figs. 2B, F and S3B, F). Chloramphenicol produced a different pattern: the nucleoid appeared compacted and frequently assumed a ring- or crescent-like morphology. Under this condition, free mCherry was depleted from the DNA-rich region, whereas mCherry-Rho was enriched over the compact nucleoid, with a central peak in its longitudinal profile (Figs. 2C, G and S3C, G). Following bicyclomycin treatment, cells became elongated and thinner, and the DAPI signal appeared in irregular patches along the cell. Both fluorescent constructs showed patchy distributions along the elongated cells (Figs. 2D, H and S3D, H).

The overlap measurements revealed differences between the two constructs under these conditions. Following rifampicin treatment, mCherry-Rho showed less spatial overlap with DNA than free mCherry in both directions of analysis. In contrast, chloramphenicol and bicyclomycin treatment increased the relative overlap of mCherry-Rho with DNA compared with free mCherry. Notably, chloramphenicol treatment markedly reduced the fraction of free-mCherry signal overlapping with DNA, consistent with its exclusion from the compacted nucleoid, whereas the corresponding fraction for mCherry-Rho increased. All three treatments significantly altered the DNA-overlap fractions of both constructs relative to untreated cells (Fig. 2I, J). The corresponding Pearson correlation measurements showed more modest changes and differed between the two constructs (Fig. S3I). Because the treatments also altered nucleoid morphology and the distribution of free mCherry, comparisons between mCherry-Rho and free mCherry under the same treatment provide the more informative assessment of the Rho-associated distribution.

### mCherry-Rho and NusG show condition-dependent spatial overlap

We next examined the distribution of mCherry-Rho relative to NusG using a strain expressing chromosomal mNeonGreen-NusG, in which the fusion plasmid (pRS2482) expressing mCherry-Rho provided the sole source of Rho. In exponential-phase cells, both proteins showed patchy distributions, but their signals overlapped only partly. Their longitudinal profiles contained multiple peaks and troughs that did not consistently coincide (Fig. 3A and Fig. S4A).

**Figure 3:**
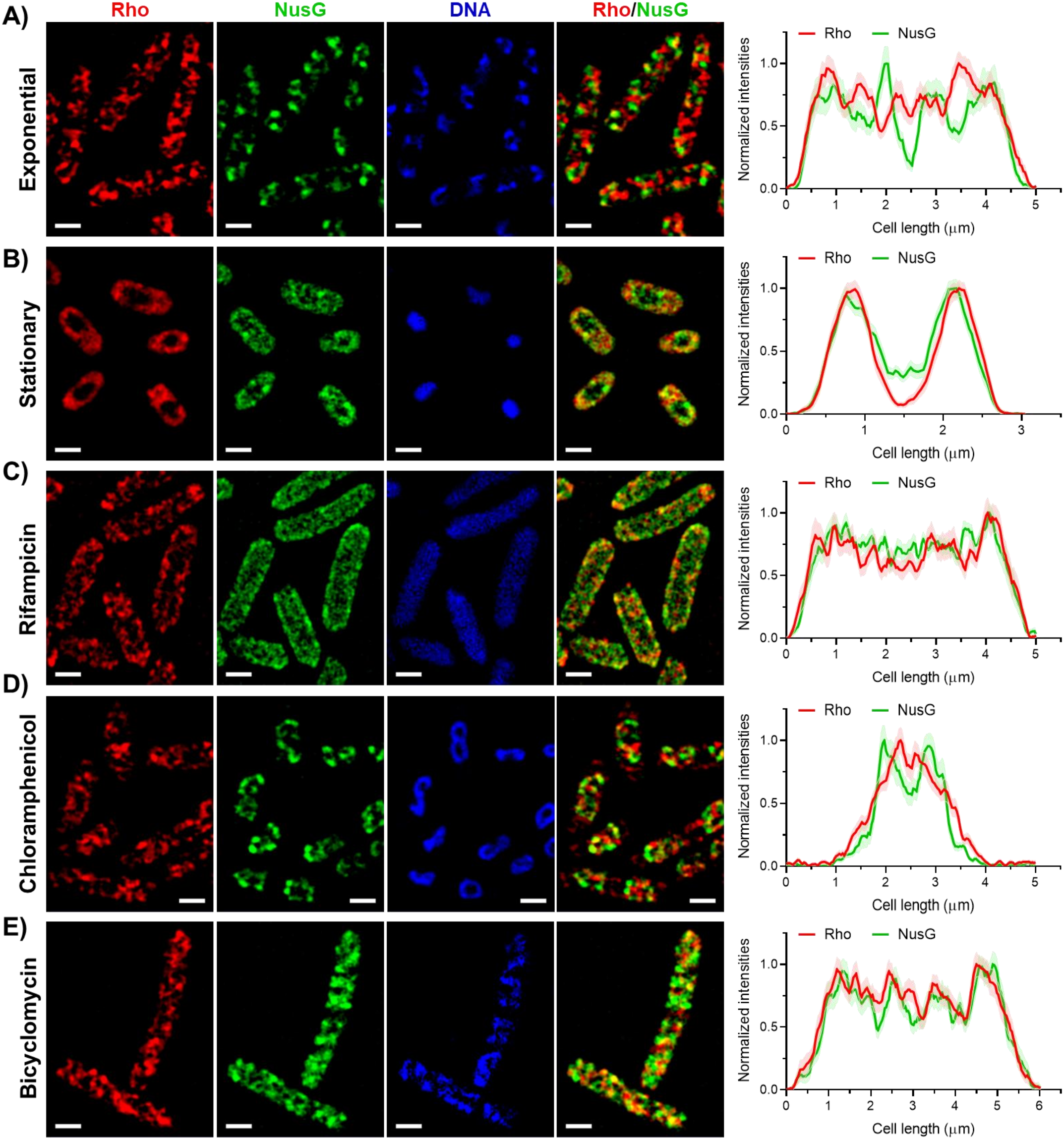
Spatial distribution of mCherry-Rho relative to NusG across growth phases and following antibiotic treatments. **(A-E)** Representative SIM images of fixed *E. coli* cells expressing chromosomal mNeonGreen-NusG and carrying pRS2482 in a Δ*rho* background. Cells were examined during exponential phase (OD_600_ ∼0.4; A), stationary phase (16 h; B), or after 30 min of treatment during exponential growth with rifampicin (200 µg/ml; C), chloramphenicol (200 µg/ml; D), or bicyclomycin (50 µg/ml; E) at 37 °C. mCherry-Rho is shown in red, mNeonGreen-NusG in green, DAPI-stained DNA in blue, and the merged Rho-NusG signals are shown alongside. Scale bars, 1 µm. Display intensity ranges are identical across conditions. Plots adjacent to the images show the mean longitudinal fluorescence intensity profiles of mCherry-Rho and NusG. Solid lines represent the mean and shaded regions the SEM (N = 40 cells). Corresponding images showing the DNA channel and quantitative colocalization analyses are presented in Fig. S4.

In stationary-phase cells, both signals displayed a peripheral distribution around the compact nucleoid. Their profiles showed two peaks separated by a central trough, which was more pronounced for mCherry-Rho (Fig. 3B and Fig. S4B). Rifampicin treatment redistributed both signals throughout the cell, although NusG appeared more evenly distributed than mCherry-Rho (Fig. 3C and Fig. S4C). After chloramphenicol treatment, both proteins were detected over and around the compact nucleoid. Their profiles contained central peaks, with the mCherry-Rho signal extending more broadly along the cell axis (Fig. 3D and Fig. S4D). Following bicyclomycin treatment, both proteins retained a patchy distribution along the elongated cells, with several peaks in their longitudinal fluorescence profiles occurring at corresponding positions (Fig. 3E and Fig. S4E).

Pearson correlation coefficients between Rho and NusG were near zero during exponential growth but increased modestly in stationary-phase and rifampicin- or bicyclomycin-treated cells, whereas chloramphenicol treatment produced no comparable increase (Fig. S4F). Relative to exponential-phase cells, a larger fraction of mCherry-Rho signal overlapped with NusG under each of the other conditions (Fig. S4G). The fraction of NusG signal overlapping with mCherry-Rho increased in stationary phase and modestly after chloramphenicol or bicyclomycin treatment, but decreased after rifampicin treatment (Fig. S4H). These measurements indicate that the extent of shared spatial distribution between the two proteins varies with cellular condition.

### mCherry-Rho and ribosome show distinct distributions after translation inhibition

We examined the spatial relationship between mCherry-Rho and ribosomes using the chromosomal *rpsB-yfp* fusion, which labels the 30S ribosomal protein S2. In exponential-phase cells, both signals appeared patchy and showed partial spatial overlap, while their longitudinal profiles contained peaks and troughs that did not consistently coincide (Fig. 4A and Fig. S5A). In stationary phase, the two signals displayed similar peripheral distributions around the compact nucleoid, and their longitudinal profiles were nearly superimposable, with two peaks flanking a central trough (Fig. 4B and Fig. S5B).

**Figure 4:**
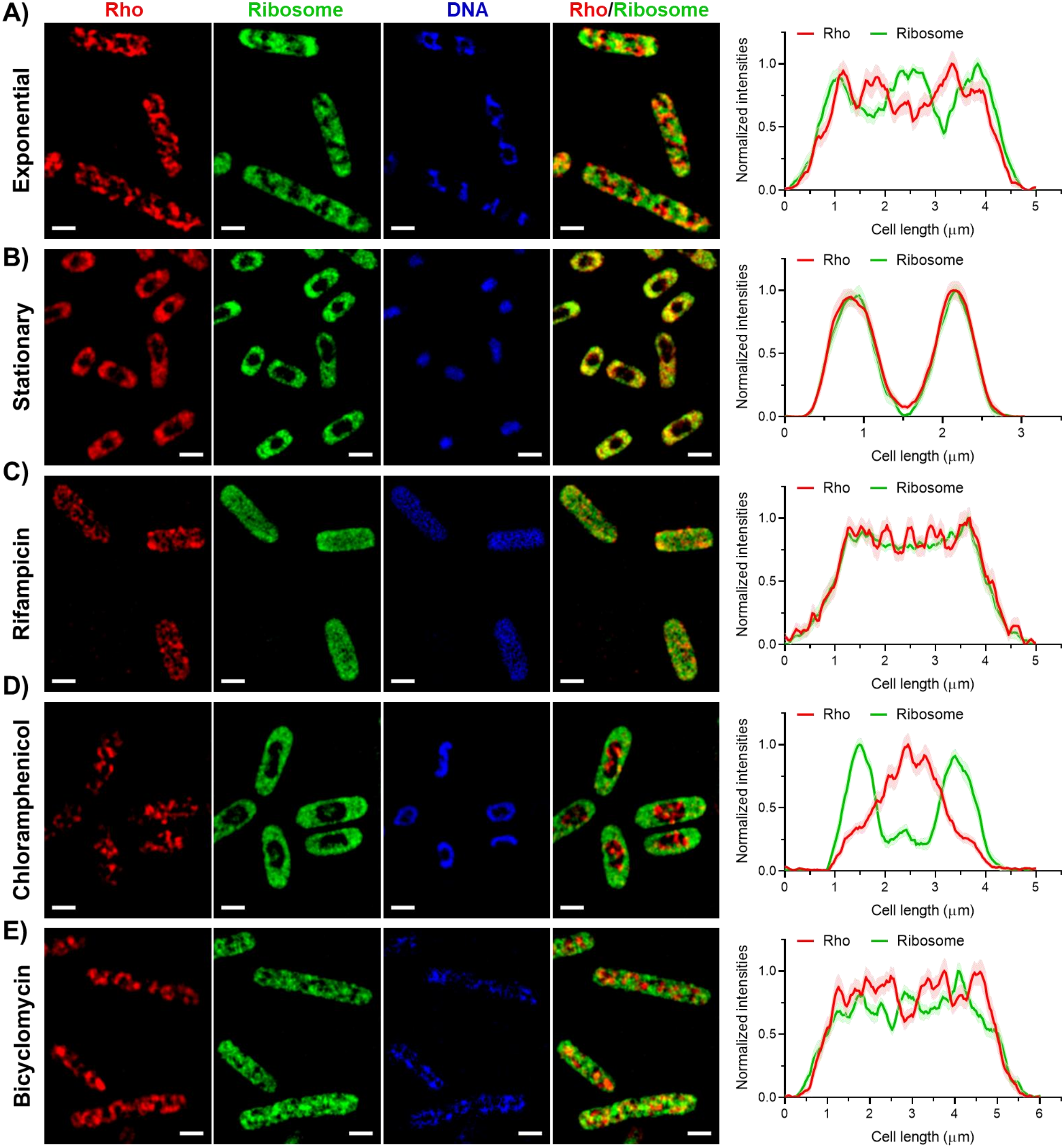
Spatial distribution of mCherry-Rho relative to ribosome across growth phases and following antibiotic treatments. **(A-E)** Representative SIM images of fixed *E. coli* cells expressing chromosomal S2-YFP (represented as ribosome) and carrying pRS2482 in a Δ*rho* background. Cells were examined during exponential phase (OD_600_ ∼0.4; A), stationary phase (16 h; B), or after 30 min of treatment during exponential growth with rifampicin (200 µg/ml; C), chloramphenicol (200 µg/ml; D), or bicyclomycin (50 µg/ml; E) at 37 °C. mCherry-Rho is shown in red, ribosome in green, DAPI-stained DNA in blue, and the merged Rho-ribosome signals are shown alongside. Scale bars, 1 µm. Display intensity ranges are identical across conditions. Plots adjacent to the images show the mean longitudinal fluorescence intensity profiles of mCherry-Rho and ribosome. Solid lines represent the mean and shaded regions the SEM (N = 40 cells). Corresponding images showing the DNA channel and quantitative colocalization analyses are presented in Fig. S5.

Rifampicin treatment resulted in a broad distribution of both signals across the cell, with longitudinal profiles that followed similar patterns (Fig. 4C and Fig. S5C). Chloramphenicol produced a pronounced separation: ribosomes were depleted from the compact nucleoid and enriched towards the cell periphery, whereas mCherry-Rho was concentrated over the DNA-containing region. Accordingly, the ribosome profile showed two peaks flanking a trough, while the mCherry-Rho profile showed a central peak (Fig. 4D and Fig. S5D). After bicyclomycin treatment, both signals remained patchy along the elongated cells (Fig. 4E and Fig. S5E).

Pearson correlation analysis showed a strong positive correlation between mCherry-Rho and ribosome in stationary phase, a weaker positive correlation after rifampicin treatment, and a negative correlation after chloramphenicol treatment. The correlation decreased modestly following bicyclomycin treatment (Fig. S5F). Because the ribosomal signal occupied a substantial portion of the cell, mCherry-Rho showed considerable spatial overlap with ribosomes under most conditions. However, this overlap decreased markedly following chloramphenicol treatment (Fig. S5G). The reciprocal measurement was more variable: the fraction of ribosome signal overlapping with mCherry-Rho was highest in stationary phase, lower than the exponential-phase value following each drug treatment, and lowest after chloramphenicol treatment (Fig. S5H). These results show that the spatial relationship between Rho and the ribosomal signal is particularly altered when translation is inhibited.

### Rho is spatially distinct from membrane-anchored RNase E

Finally, we examined mCherry-Rho relative to RNase E-GFP, the catalytic component of the RNA degradosome, using strains expressing either full-length RNase E (WT) or a variant lacking its membrane-targeting sequence (ΔMTS). In cells expressing full-length RNase E, the GFP signal formed a peripheral, beaded outline, whereas mCherry-Rho was distributed predominantly within the cell interior (Fig. 5A and Fig. S6A). The longitudinal profiles reflected this difference: RNase E-GFP showed prominent signals near the cell ends and reduced signal across the central region, while mCherry-Rho was distributed more broadly along the cell axis (Fig. 5A). In stationary phase, RNase E-GFP remained concentrated at the cell periphery, while the mCherry-Rho ring was positioned further inside the cell (Fig. 5B and Fig. S6B).

**Figure 5:**
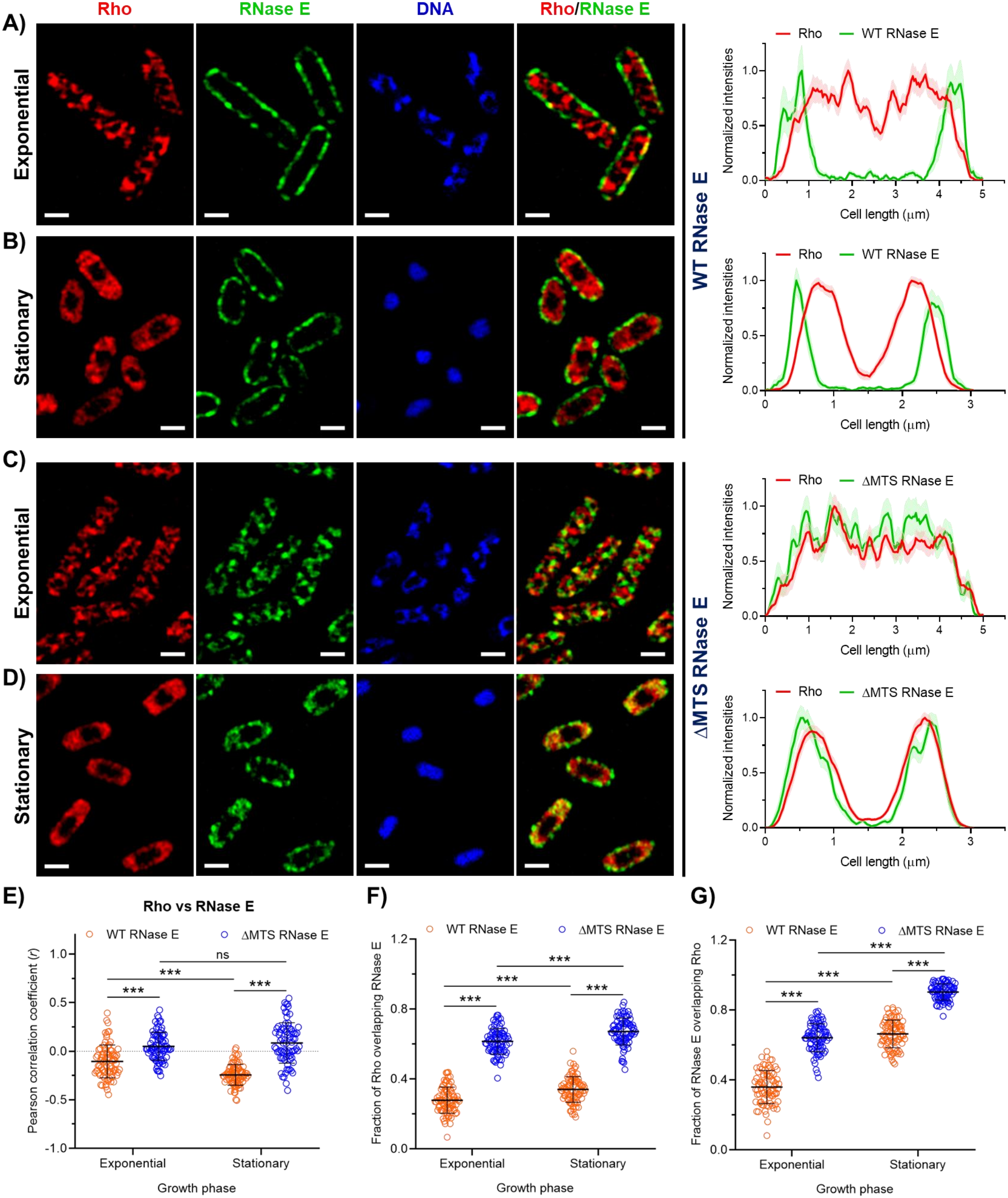
Spatial relationship between mCherry-Rho and full-length or ΔMTS RNase E during exponential and stationary phases. **(A-D)** Representative SIM images of fixed *E. coli* NCM3416 Δ*rho* cells carrying pRS2482 and expressing either full-length RNase E-GFP (WT RNase E; A, B) or RNase E lacking its membrane-targeting sequence (ΔMTS RNase E; C, D). Cells were examined during exponential phase (OD_600_ ∼0.4; A, C) or stationary phase (16 h; B, D). mCherry-Rho is shown in red, RNase E-GFP in green, DAPI-stained DNA in blue, and merged Rho-RNase E signals are shown alongside. Scale bars, 1 µm. Display intensity ranges are identical across conditions. Plots adjacent to the images show the mean longitudinal fluorescence intensity profiles of mCherry-Rho and RNase E. Solid lines represent the mean and shaded regions the SEM (N = 40 cells). **(E-G)** Quantification of the spatial relationship between Rho and RNase E: Pearson correlation coefficient (E), fraction of Rho signal overlapping with RNase E (F), and fraction of RNase E signal overlapping with Rho (G). Measurements were calculated from pixels above background in both channels. Each dot represents one cell (N = 80); horizontal lines and error bars indicate mean ± SD. Brackets indicate comparisons between the two strains within each growth phase and between growth phases within each strain. ***p < 0.001; ns, not significant (two-tailed Welch’s t-test). Corresponding images showing the DNA channel are presented in Fig. S6, and the effect of bicyclomycin treatment on the spatial relationship between Rho and full-length RNase E is shown in Fig. S7.

In the ΔMTS strain, RNase E-GFP was more broadly distributed in exponential-phase cells and showed a granular peripheral pattern in stationary-phase cells. Under both conditions, its signal occupied more of the same cellular space as mCherry-Rho than did full-length RNase E (Fig. 5C,D and Fig. S6C,D). Quantification confirmed higher fractions of both proteins overlapping with the other in the ΔMTS strain during both growth phases. Pearson correlation coefficients were negative for full-length RNase E and close to zero for ΔMTS RNase E (Fig. 5E). The fractions of the two signals overlapping with each other were higher during stationary phase than during exponential phase in both strains, with a more pronounced increase in the ΔMTS RNase E background (Fig. 5F, G). Together, these observations indicate that the increased spatial overlap in the ΔMTS strain likely reflects the broader intracellular distribution of RNase E following loss of its membrane anchor, whereas the stationary-phase ring-like distribution of mCherry-Rho remains unaffected by the RNase E membrane-targeting sequence.

We also examined whether inhibition of Rho ATPase activity alters its spatial relationship with membrane-anchored RNase E by treating cells co-expressing full-length RNase E-GFP and mCherry-Rho with bicyclomycin. Treatment produced elongated, thinner cells and a more extended DAPI distribution, while the peripheral RNase E-GFP pattern and patchy mCherry-Rho distribution remained visibly similar to those in untreated cells. Pearson correlation and both overlap fractions showed modest decreases following treatment (Fig. S7). These observations suggest that, despite modest changes in spatial correlation and overlap following bicyclomycin treatment, the overall spatial separation between Rho and membrane-anchored RNase E is largely preserved.

## Discussion

The intracellular distribution of Rho changes with the physiological state of *E. coli* and with perturbations that alter transcription, translation, or Rho activity. Using SIM, we compared functional mCherry-Rho with the nucleoid and three components of RNA metabolism: NusG, ribosomes, and RNase E. Rho displayed distinct spatial patterns, ranging from discontinuous patches during exponential growth to a peripheral ring in stationary phase, and was redistributed differently following antibiotic treatments. Although these observations do not identify the molecular interactions or RNA substrates underlying these patterns, they reveal that Rho organization is responsive to cellular physiology, providing a spatial framework for investigating Rho function. Importantly, these findings extend the understanding of Rho regulation beyond its biochemical activity and RNA substrate recognition by highlighting intracellular spatial organization as another aspect of its cellular context.

During exponential growth, mCherry-Rho formed discontinuous patches that partially overlapped with the nucleoid, NusG, and ribosomal signals. This pattern differed from the diffuse distribution of free mCherry, indicating that it was not simply the distribution of a soluble fluorescent protein. Partial overlap with NusG is consistent with the established functional relationship between these factors: NusG associates with elongating RNA polymerase and can stimulate Rho-dependent termination (31–35). However, spatial overlap does not establish direct association. Because S2-YFP labels the 30S ribosomal protein S2 but does not distinguish translating ribosomes from free or inactive ribosomal particles, its distribution cannot be interpreted exclusively as a map of active translation. Together, these observations suggest that Rho occupies multiple intracellular regions during rapid growth, potentially reflecting the diversity of RNA substrates and cellular processes with which it is involved. This distribution places Rho within a spatial context shared with components of transcription and translation, processes that are closely interconnected in bacteria and collectively influence the availability of nascent RNA to Rho.

During stationary phase, mCherry-Rho, NusG, and ribosomal signals displayed peripheral patterns surrounding the compact nucleoid. The free-mCherry control remained distributed throughout the cell, including the DNA-containing region, arguing that the peripheral Rho pattern was not simply a consequence of cell geometry or nucleoid compaction. This comparison supports a growth-state-dependent change in the distribution of the Rho fusion, although it does not establish whether the ring reflects active recruitment or passive redistribution during stationary-phase remodeling. A similar peripheral distribution of Rho has been reported in *Salmonella* (39), suggesting that this spatial reorganization may not be restricted to *E. coli*. The observation of a comparable pattern in two bacterial species raises the possibility that growth-associated spatial redistribution is a broader feature of Rho organization. The functional significance of this ring, however, remains to be established.

Chloramphenicol treatment provides insight into how Rho distribution may respond to changes in transcription-translation coupling. Following treatment, the ribosomal signal shifted towards the cell periphery, whereas mCherry-Rho remained enriched over the compact nucleoid and showed a negative spatial correlation with ribosomes. NusG was also detected over and around the nucleoid. Chloramphenicol inhibits translation and disrupts the normal coordination between transcription and translation, altering ribosome and nucleoid organization (30, 40). Translating ribosomes can protect nascent transcripts from Rho loading, whereas disruption of transcription-translation coupling can expose RNA segments that would otherwise remain associated with ribosomes (22–24). The observed distribution is therefore consistent with the possibility that translation inhibition increases the availability of transcripts to Rho in nucleoid-associated regions. NusG may provide a spatial context for Rho-dependent termination, given its established role in coupling transcriptional elongation to Rho activity (31–35). Nevertheless, transcript accessibility and Rho loading were not measured directly, so increased access to ribosome-free transcripts remains a plausible interpretation rather than a demonstrated mechanism. Thus, the spatial separation of Rho and ribosomal signals following translation inhibition provides an additional cellular perspective on the established relationship between translation status and Rho access to nascent RNA.

Rifampicin treatment produced a distinct response. Transcription inhibition was accompanied by nucleoid decondensation and broad redistribution of mCherry-Rho, NusG, and ribosomal signals across the cell. The redistribution of these factors may reflect changes in chromosome organization following the loss of ongoing transcription. Importantly, free mCherry also became broadly distributed following treatment, indicating that the response cannot be attributed solely to a specific redistribution of Rho. Thus, these changes should be interpreted in the context of the accompanying cellular reorganization. These observations further emphasize that the intracellular distribution of Rho is associated with the organization of the transcriptionally active chromosome and is sensitive to changes in the overall cellular architecture.

Bicyclomycin, an inhibitor of Rho ATPase activity, produced a different phenotype. Although treated cells became elongated and thinner, mCherry-Rho retained a patchy distribution and showed greater spatial proximity to the nucleoid than free mCherry. This distinction suggests that the observed pattern is not explained entirely by the altered morphology of treated cells. Its spatial relationship with NusG also changed, with increased co-occurrence and correlation, while its correlation with ribosomes decreased modestly. Rho may remain localized to particular cellular regions when ATP-driven translocation is inhibited. This raises the possibility that Rho recruitment or retention at RNA-associated sites can be separated from ATP-dependent translocation, although altered cell morphology and nucleoid organization may also contribute. The distinct response to bicyclomycin, compared with transcription and translation inhibition, further suggests that Rho localization is not simply a passive reflection of cellular organization but may also be influenced by its own functional state. This possibility warrants further investigation.

Comparison with RNase E further illustrates the spatial organization of Rho relative to RNA-processing machinery. Full-length RNase E-GFP displayed a predominantly peripheral distribution, consistent with its association with the inner membrane through the membrane-targeting sequence (37, 38), whereas mCherry-Rho was primarily distributed within the cell interior. Deletion of the RNase E membrane-targeting sequence broadened its intracellular distribution and increased its spatial overlap and Pearson correlation with mCherry-Rho. This increased spatial correspondence likely reflects the redistribution of RNase E following loss of its membrane anchor, rather than evidence of a direct functional association.

Interestingly, a previous study in *Rhodobacter capsulatus* identified Rho as a major, firmly associated component of an RNase E-containing degradosome (41). This provides a precedent for an association between Rho and RNA-degrading machinery in bacteria and raises the possibility of coordination between transcription termination and RNA degradation. However, our imaging data do not establish such an association in *E. coli*. Notably, the stationary-phase ring-like distribution of Rho persisted in the ΔMTS background, indicating that this pattern does not depend on RNase E membrane anchoring. Bicyclomycin treatment caused modest reductions in Pearson correlation and fluorescence-overlap measurements between Rho and full-length RNase E, while their overall distributions remained broadly similar. These changes suggest that their spatial relationship may be influenced by the functional state of Rho, although they do not demonstrate dissociation or a change in physical interaction. Together, these observations highlight a potentially important spatial relationship between Rho and RNA-processing machinery that requires further investigation.

Collectively, our findings place spatial organization alongside established determinants of Rho-dependent transcription termination, including RNA accessibility, translation status, and NusG-mediated interactions with the transcription machinery (22–24, 31–35). By examining Rho in relation to NusG, ribosomes, and RNase E across different physiological states, we show that its spatial relationships with RNA-metabolism components are dynamic and responsive to cellular conditions (Fig. 6). These observations add an intracellular spatial dimension to established models of Rho regulation and raise the possibility that cellular organization influences the environments in which Rho encounters its substrates. Although our findings do not establish spatial organization as a direct regulatory mechanism, they provide a basis for investigating its potential contribution to bacterial adaptation.

**Figure 6:**
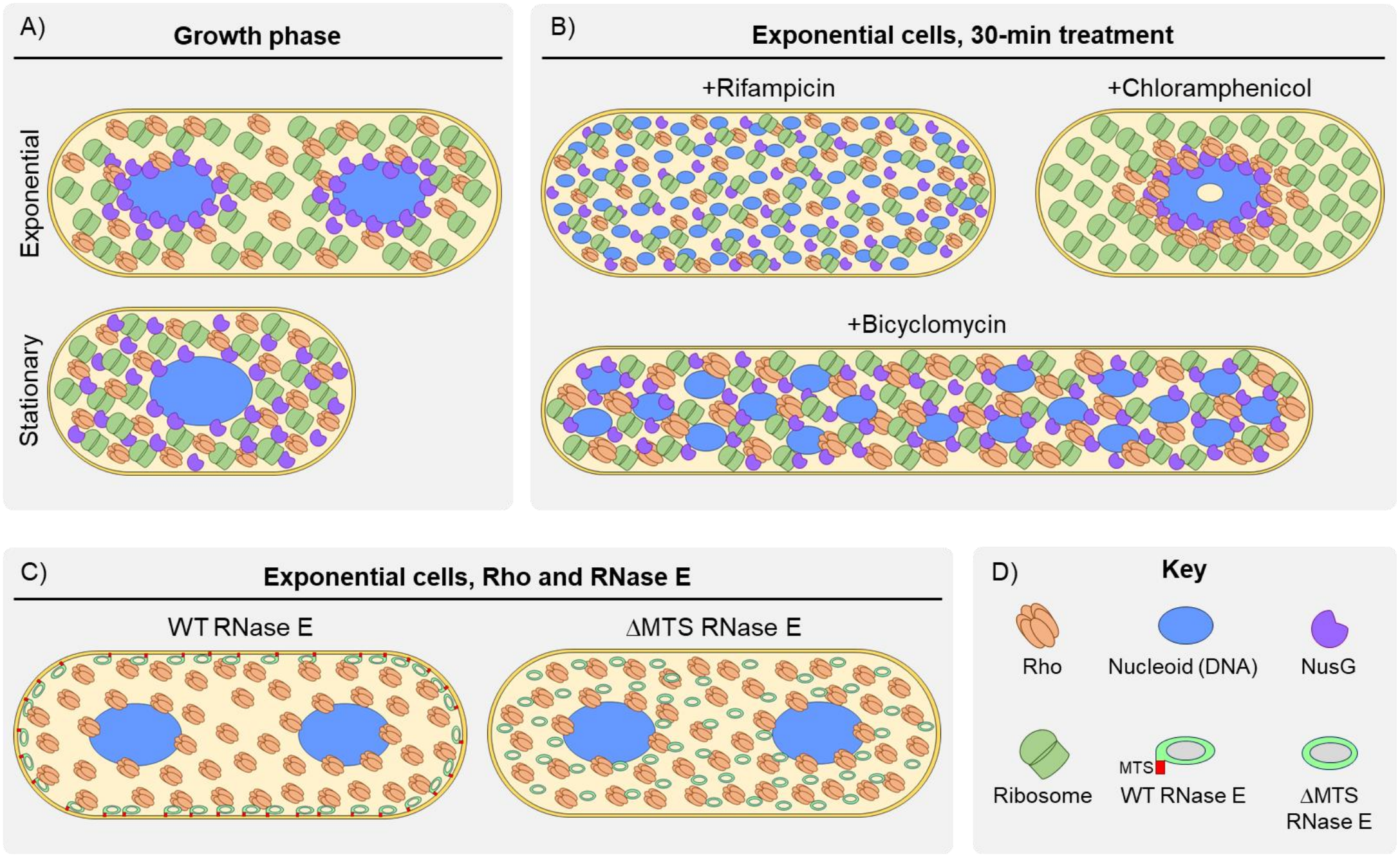
Working model illustrating the condition-dependent intracellular distribution of Rho in E. coli. Schematic representation of the spatial distributions observed in Figs. 1-5 and Figs. S1-S7. **(A)** During exponential growth, Rho (orange) forms discontinuous patches that occupy regions overlapping partly with the nucleoid (blue), NusG (purple), and ribosomal components (green). During stationary phase, Rho, NusG, and ribosomal components display peripheral distributions surrounding the compact nucleoid. **(B)** Effects of antibiotic treatments during exponential growth. Rifampicin treatment is associated with nucleoid decondensation and redistribution of Rho, NusG, and ribosomal components across the cell. Chloramphenicol treatment is associated with nucleoid compaction, redistribution of ribosomal components towards the cell periphery, and enrichment of Rho and NusG over the nucleoid. Bicyclomycin treatment produces elongated cells in which Rho retains a patchy distribution and shows increased spatial proximity to nucleoid regions. **(C)** Full-length RNase E (WT), anchored to the inner membrane through its membrane-targeting sequence (MTS; red), displays a peripheral distribution that is largely spatially distinct from Rho. In the ΔMTS background, RNase E is distributed more broadly within the cell and exhibits increased spatial overlap with Rho. **(D)** Color key. Schematic representations are not drawn to scale. The illustrated distributions represent spatial overlap or separation and do not imply direct molecular interactions or binding.

Some limitations of this study remain. Fixed-cell imaging provides snapshots of Rho distribution rather than capturing its dynamics within individual cells. In addition, S2-YFP does not distinguish actively translating ribosomes from free or inactive ribosomal particles, and RNA localization was not directly examined. Future studies combining RNA localization analysis with quantitative live-cell imaging will help determine whether and how spatial reorganization influences Rho-dependent transcription termination.

## Materials and Methods

### Materials

Primers (Supplementary Table S1) were synthesized by Eurofins Genomics India Pvt. Ltd. or Barcode Biosciences. Restriction enzymes and other cloning enzymes were obtained from New England Biolabs. Antibiotics were purchased from Sigma, except bicyclomycin (BCM), which was obtained from Santa Cruz Biotechnology. For immunoblotting, 0.45-µm PVDF membranes (Cytiva, catalog no. 10600023), anti-mCherry antibody (Abcam, catalog no. AB167453) and HRP-conjugated anti-rabbit IgG secondary antibody (Sigma, catalog no. A0545) were used. Rabbit polyclonal anti-Rho antibody was generated in-house at the institutional animal facility. Reagents for microscopy sample preparation included 1x PBS (Gibco), 37% formaldehyde (Sigma), DAPI (Invitrogen), poly-L-lysine solution (0.1% w/v; Sigma, catalog no. P8920), No. 1.5 coverslips (22 x 22 mm; Corning), frosted microscope slides (BLUE STAR) and Zeiss immersion oil. All other chemicals were obtained from Sigma or Thermo Fisher Scientific.

### Bacterial strains, plasmids and growth conditions

All bacterial strains used in this study (Table 1) were derived from *Escherichia coli* MG1655 or NCM3416. The strains carrying chromosomal fluorescent fusions were obtained as gifts: MG1655 *rpsB-yfp* (encoding YFP fused to the 30S ribosomal protein S2) from J. C. Weisshaar (University of Wisconsin-Madison, USA); MG1655 expressing mNeonGreen-NusG (mNeonGreen fused to the N terminus of NusG) from A. N. Kapanidis (University of Oxford, UK); and NCM3416 expressing either full-length RNase E-GFP (*rne-gfp*) or RNase E lacking its membrane-targeting sequence (*rne*(ΔMTS)-*gfp*) from A. J. Carpousis (Université de Toulouse, France) (37, 42, 43). The chromosomal *rho* deletion was transferred from RS1306, a laboratory strain carrying a kanamycin-resistance-marked deletion of *rho*.

**Table 1:** List of strains and plasmids used in this study:

| **Strain ID** | **Description** | **Reference** |
|---|---|---|
| DH5α | *E. coli K12, F- ø80dlacZΔM15 Δ(lacZYA-argF) U169 recA1 endA1 hsdR17(rk-, mk+) phoA supE44 λ- thi-1 gyrA96 relA1* | Lab stock |
| MG1655 | *E. coli K12, F-λ-ilvG-rfb-50rph-1* | Lab stock |
| NCM3416 | *E. coli K12, F-λ-zib-207::Tn10* | (37) |
| RS1306 | MG1655 Δ*rho::kan*, with pHYD1201 shelter plasmid, Amp<sup>R</sup>, Kan<sup>R</sup> | (45) |
| RS1840 | MG1655 (AFS55), *rpsB::rpsB-yfp-kan*, Kan<sup>R</sup> | (43) |
| RS2213 | RS1840, Δ*kan* by pCP20 plasmid | This study |
| RS2433 | MG1655, *nusG::mNeonGreen-nusG frt-kan-frt*, Kan<sup>R</sup> | (42) |
| RS2434 | RS2433, Δ*kan* by pCP20 plasmid | This study |
| RS2440 | NCM3416 (Kti164), *rne::rne-gfp* | (37) |
| RS2441 | NCM3416 (Kti491), *rne::rne(ΔMTS)-gfp* | (37) |
| **Plasmid** | **Description** | **Reference** |
| pHYD1201 | WT *rho*<sup>+</sup> subcloned from pHYD567 into *HindIII-SalI* sites of pAM34 (pMB1; IPTG dependent replicon), Amp<sup>R</sup> | (46) |
| pRS317 | pHYD567 - 3.3 kb *NsiI* fragment carrying WT *rho*<sup>+</sup> cloned from *λ* phage 556 of Kohara library into *PstI* site of pCL1920, Spec<sup>R</sup>, Strep<sup>R</sup> | (46) |
| pRS319 | pCL1920 - A low copy number plasmid with *pSC101 ori* site, Spec<sup>R</sup> | (46, 47) |
| pRS766 | pCP20 (ts), *Flp recombinase*, Amp<sup>R</sup>, Cam<sup>R</sup> | (48) |
| pRS2246 | *mCherry* cloned at *SacI-HindIII* sites of pCL1920 under *rho* promoter, Spec<sup>R</sup> | This study |
| pRS2482 | *mCherry-rho* cloned at *SacI-HindIII* sites of pCL1920 under *rho* promoter, Spec<sup>R</sup> | This study |
| **Phage** | **Description** | **Reference** |
| P1 | *E. coli* Bacteriophage P1 (lysate) | Lab stock |

The mCherry constructs were based on the low-copy-number, spectinomycin-resistant plasmid pCL1920 (Table 1). Plasmid pRS2482 encodes Rho with mCherry fused to its N terminus through a flexible 15-residue linker, (GGGGS)_3_, under the control of the native *rho* promoter. Plasmid pRS2246 expresses mCherry alone from the same promoter and was used as the free-mCherry control. The temperature-sensitive plasmid pCP20 was used for excision of kanamycin-resistance cassettes.

Bacteria were grown in Luria-Bertani (LB) medium supplemented with ampicillin (100 µg/ml), spectinomycin (50 µg/ml) or kanamycin (50 µg/ml), as appropriate for the plasmid or resistance marker carried by each strain. Primary cultures were initiated by inoculating a few colonies from a plate streaked from a glycerol stock into 5 ml of LB medium and incubating overnight (16 h) at 37 °C with shaking at 200 rpm. For exponential-phase cultures, the primary cultures were diluted 1% (v/v) into 20 ml of fresh LB medium in 100-ml flasks and grown under the same conditions for approximately 2 h, until an OD_600_ of approximately 0.4 was reached. Stationary-phase cultures were obtained by growing the secondary cultures for 16 h (OD_600_ > 2). Spectinomycin was included on streak plates and in all cultures of strains carrying pRS2482 or pRS2246; strains lacking these plasmids were grown without spectinomycin.

### Plasmid and strain construction

Plasmid pRS2482 was constructed by overlap-extension PCR (44) and cloned into the SacI and HindIII sites of pCL1920. One PCR fragment contained the *rho* promoter region and the *mCherry* coding sequence, whereas the second contained the *rho* coding sequence. The promoter-containing fragment included the *rho* leader sequence (*rhoL*) and the terminal 22 bp of *trxA*, the gene immediately upstream of the *rho* promoter. The two fragments were joined through a 45-bp overlap encoding the linker sequence (5′-GGAGGAGGAGGATCAGGAGGAGGAGGATCAGGAGGAGGAGGATCA-3′), which was incorporated into the primers. The control plasmid pRS2246 was constructed using the same strategy, except that the overlap comprised the first 24 bp of *mCherry*, beginning at its start codon, and the 24 bp immediately upstream of the *rho* start codon. Both plasmids were verified by Sanger sequencing.

To generate strains in which mCherry-Rho served as the sole source of Rho, pRS2482 was introduced into wild-type MG1655, the MG1655-derived *rpsB-yfp* and mNeonGreen-*nusG* strains, and the NCM3416-derived *rne-gfp* and *rne*(ΔMTS)-*gfp* strains. Where present, chromosomal kanamycin-resistance cassettes were first removed using pCP20. Ampicillin-resistant colonies were selected on LB agar at 30 °C, and cassette excision was confirmed by PCR. The pCP20 plasmid was subsequently cured by incubating the cells at 42 °C for one additional generation. Chromosomal *rho* was then deleted from each pRS2482-containing strain by P1 transduction using a lysate prepared from RS1306. Transductants were selected on kanamycin-containing medium, and deletion of *rho* was confirmed by PCR. Plasmid pRS2246 was introduced into wild-type MG1655, which retained its chromosomal *rho* gene, to generate the free-mCherry control strain used in both growth phases and antibiotic-treatment experiments.

### Growth assay and immunoblotting

To assess whether the mCherry-Rho fusion supported normal cell growth, MG1655 Δ*rho* carrying pRS2482 was compared with wild-type MG1655 using a SpectraMax M5 microplate reader. Overnight cultures initiated from three independent colonies of each strain were diluted 1% (v/v) into 200 µl of fresh LB medium per well in a 96-well plate. The cultures were incubated at 37 °C with continuous shaking for 7 h, and OD_600_ was recorded at 15-min intervals.

For immunoblotting, wild-type MG1655, MG1655 Δ*rho* carrying pRS2482, and MG1655 carrying pRS2246 were grown from overnight cultures to an OD_600_ of approximately 0.4. Spectinomycin was included for plasmid-bearing strains. A 200-µl aliquot of each culture was harvested by centrifugation at 5,000 x *g* for 5 min at room temperature, and the supernatant was removed completely. Cell pellets were resuspended in 50 µl of 1x SDS loading buffer containing β-mercaptoethanol and heated at 95 °C for 10 min. The lysates were clarified by centrifugation at 10,000 x *g* for 10 min, and 20 µl of the resulting supernatant was separated by electrophoresis on a 10% SDS-polyacrylamide gel. Because equal culture volumes were harvested at the same OD_600_, approximately equivalent numbers of cells were loaded for each strain. Proteins were transferred onto 0.45-µm PVDF membranes (Cytiva) by wet transfer using a Bio-Rad transfer system. Membranes were blocked for 1 h in 4% skim milk prepared in 1x TBST and incubated overnight at 4 °C with rabbit polyclonal anti-mCherry (1:8,000) or anti-Rho (1:60,000) antibody on separate blots. Following three washes with 1x TBST, membranes were incubated for 1 h at room temperature with HRP-conjugated anti-rabbit IgG secondary antibody (1:8,000). Immunoreactive bands were detected using ECL Western Blot Substrates (Thermo Fisher Scientific) and imaged with an ImageQuant LAS 500 chemiluminescence system (GE Healthcare).

### Antibiotic treatments

Rifampicin and chloramphenicol were prepared as stock solutions at 50 mg/ml in dimethyl sulfoxide (DMSO) and ethanol, respectively, whereas bicyclomycin was prepared at 2 mg/ml in water. Overnight cultures of MG1655 Δ*rho* and the other pRS2482-containing host strains, except the *rne*(ΔMTS)-*gfp* strain, were diluted 1:100 into fresh LB medium and grown to an OD_600_ of approximately 0.4, as described above. The free-mCherry control strain (MG1655 carrying pRS2246) was grown in parallel under the same conditions. Each culture was divided into 4-ml aliquots and treated for 30 min at 37 °C with shaking with rifampicin (200 µg/ml), chloramphenicol (200 µg/ml) or bicyclomycin (50 µg/ml), at the indicated final concentrations. An untreated aliquot of each culture served as the control. All strains, including the pRS2246 control, were subjected to the three antibiotic treatments, except the *rne*(ΔMTS)-*gfp* strain, which was examined only under untreated conditions. Following treatment, cells were fixed and processed for SIM as described below.

### Sample preparation

Cells were harvested from exponential-phase cultures (OD_600_ approximately 0.4; 4 ml, including antibiotic-treated aliquots) or stationary-phase cultures (16 h; 0.5 ml). Formaldehyde was added directly to each culture to a final concentration of 1% (v/v), and cells were cross-linked for 1 min at 37 °C. Cross-linking was quenched by adding glycine to a final concentration of 100 mM, followed by incubation for 10 min at room temperature. Cells were collected by centrifugation at 5,000 x *g* for 3 min at room temperature and washed three times with 1 ml of 1x PBS (pH 7.4). For nucleoid staining, cell pellets were resuspended in 100 µl of DAPI solution (10 µg/ml in 1x PBS) and incubated at 25 °C for 20 min in the dark. Unbound DAPI was removed by two washes with 1 ml of 1x PBS, and the cells were finally resuspended in 100 µl of 1x PBS. To maintain a uniform cell density and minimize cell movement during imaging, 5 µl of the cell suspension was spotted onto poly-L-lysine-coated coverslips. The coverslips were inverted onto clean microscope slides, sealed along the edges with nail polish to prevent evaporation, and imaged immediately.

### SIM imaging

Fixed cells were imaged at 25 °C using a Zeiss Elyra 7 super-resolution microscope equipped with lattice structured illumination microscopy (SIM) and controlled using ZEN Black software (version 3.0 SR). Images were acquired using a Plan-Apochromat 63x/1.4 NA oil-immersion objective and a 1.6x tube lens. DAPI-stained DNA was excited at 405 nm; green and yellow fluorescent fusions (mNeonGreen-NusG, S2-YFP (ribosome) and RNase E-GFP) were excited at 488 nm; and mCherry-Rho or free mCherry was excited at 561 nm. MG1655 Δ*rho* carrying pRS2482 and MG1655 carrying pRS2246, which lacked a green fluorescent fusion, were imaged using the 405- and 561-nm channels only. Emitted fluorescence was collected using an LBF 405/488/561/642 filter set and detected with an sCMOS camera equipped with a CLHS interface. Images were acquired at a single focal plane corresponding to the cell mid-plane, where signals in all channels appeared sharpest, using 13 phase images. SIM reconstruction was performed using the SIM processing module in ZEN Black.

### Image analysis

Reconstructed 16-bit images were analyzed using ZEN Blue software (version 3.3.89.0000) with a linear intensity scale to preserve the proportional relationship between displayed and measured fluorescence intensities. Only isolated, single cells were included in the analysis; overlapping cells and cells that were out of focus were excluded.

To examine the spatial distribution of fluorescently tagged proteins and DAPI-stained DNA, fluorescence intensity profiles were generated using the Profile tool along the longitudinal axis of individual cells of similar length. Each profile was drawn as close as possible to the cell center and extended beyond both cell poles to include background signal at either end. Profile lengths were approximately 5-6 µm for exponential-phase cells and 3 µm for the smaller stationary-phase cells. Each profile was normalized to its own maximum intensity before averaging. Profiles from 40 cells per condition were averaged point by point from the beginning of the profile and plotted as normalized fluorescence intensity against distance along the cell axis.

Colocalization analysis was performed on 80 individual cells per condition using the Colocalization tool in ZEN Blue. For each image, a rectangular region outside the cells was used to determine the background intensity in the two channels, and pixels below the corresponding background levels were excluded. A second rectangular region encompassing each cell was then used for the colocalization analysis. Spatial correlation was assessed using Pearson’s correlation coefficient (*r*), calculated from pixels above background in both channels. Colocalization was also quantified using the threshold Manders’ coefficients M1 and M2, reported by ZEN Blue as weighted colocalization coefficients. M1 represents the fraction of the above-background intensity in channel 1 that coincides with above-background pixels in channel 2, whereas M2 represents the corresponding fraction of channel 2 intensity coinciding with channel 1. Both directions of overlap were quantified and are identified in the figures according to the channel of interest. For three-channel images, only the two channels relevant to each comparison were selected for the analysis.

### Statistical analysis

All imaging experiments, including exponential-phase, stationary-phase and antibiotic-treatment conditions, were performed using three biological replicates. Growth curves represent the mean of three independent colonies per strain, with error bars indicating the standard error of the mean (SEM). Fluorescence intensity profiles were generated from 40 cells per condition and are presented as the mean with SEM. Colocalization measurements, including Pearson’s correlation coefficients and M1 and M2 coefficients, were obtained from 80 cells per condition and are presented as mean ± standard deviation (SD). Statistical comparisons were performed using a two-tailed Welch’s *t*-test, assuming unequal variances (type 3 T.TEST in Microsoft Excel). For the NusG, ribosome and RNase E datasets, each condition was compared with the corresponding exponential-phase condition. Differences were considered statistically significant at *p* < 0.05 and are indicated as follows: * *p* < 0.05*, ** p < 0.01 and *** p < 0.001,* ns, not significant. Graphs were prepared using GraphPad Prism 8.

## Acknowledgments

We are grateful to Professor James C. Weisshaar, University of Wisconsin, Madison, USA, for the generous gift of MG1655 strains with *rpsB-yfp* (YFP fused to the S2 protein of the 30S ribosomal subunit) and *rpoC-ygfp* (yGFP fused to the β’ subunit of RNA polymerase). The MG1655 strain with *mNeonGreen-nusG* (mNeonGreen GFP fused to the N-terminal of NusG) was a kind gift from Achillefs N. Kapanidis, Department of Physics, University of Oxford, UK. We sincerely thank Dr. Subhadeep Chatterjee (BRIC-CDFD, Hyderabad) for his careful and critical evaluation of the manuscript, insightful comments, and constructive suggestions, which helped improve the clarity, and overall presentation of this work. We also thank Dr. Ajay Khatri and Mr. Saraf Kanishk (BRIC-CDFD, Hyderabad) for their critical reading of the manuscript and valuable suggestions. During the preparation of this manuscript, the authors used Claude AI (Anthropic; Sonnet 5.5) and ChatGPT (Open AI) to improve the clarity and language of the text. The authors reviewed and edited all output, verified all citations, and take full responsibility for the content of the manuscript.

## Funding

This work was supported by the Department of Biotechnology, Government of India, Grant [BT/PR44844/MED/29/1600/2022] to RS. AB is a senior research fellow of the University Grants Commission, Government of India. RS was an ANRF JC Bose Fellow.

## Notes

### Competing Interest Statement

The authors have declared no competing interest.

