## Supplementary Materials for "Physiological state-dependent spatial organization of Rho in *Escherichia coli*"

[†]Deceased.

[#]Email: abhijeetbehera@cdfd.org.in, abhijeetbehera215@gmail.com

**Supplementary Table S1:** List of oligos used for PCR and cloning purpose in this study are listed below.

| Oligo ID | Description | Sequence (5’ to 3’) |
| --- | --- | --- |
| RS298 | *rho* internal FP (325-360 bp) | CGCTATTTTGCGCTGCTGAAAGTTAACG<br>AAGTTAAC |
| RS299 | *rho* internal RP (955-990 bp) | AACTTCGTCCATTTTAGAACCGGTATCGA<br>TAAGCGC |
| RS300 | *rho* internal FP (961-996 bp) | ATCGATACCGGTTCTAAAATGGACGAAG<br>TTATCTAC |
| RS301 | *rho* internal RP (335-370 bp) | GTTTGTCGAAGTTAACTTCGTTAACTTTC<br>AGCAGCG |
| RS645 | *kan*-specific k1 RP | CAGTCATAGCCGAATAGCCT |
| RS646 | *kan* -specific k2 FP | CGGTGCCCTGAATGAACTGC |
| RS647 | *kan* -specific kt RP | CGGCCACAGTCGATGAATCC |
| RS2213 | pCL1920 vector-specific FP | GCACCCCAGGCTTTACACTTT |
| RS2214 | pCL1920 vector-specific RP | ATGTGCTGCAAGGCGATTAAG |
| RS2215 | *mCherry* internal RP (43-63 bp) | CACCTTGAAGCGCATGAACTC |
| RS2216 | *mCherry* internal FP (634-654 bp) | GACTACACCATCGTGGAACAG |
| RS2223 | *rho* internal RP (886-906 bp) | ACCAAAGAAGCGTTTCGGACG |
| RS2303 | *rhoL* downstream region RP with mCherry (with start codon) seq at 5’ | CTCCTCGCCCTTGCTCACCATAGTGGTGT<br>GAGTTCTTAAACTTGG |
| RS2304 | *mCherry* (with start codon) FP with *RhoL* downstream region seq at 5’ | AGTTTAAGAACTCACACCACTATGGTGA<br>GCAAGGGCGAGGAG |
| RS2309 | *mCherry* (without stop codon) RP with linker seq at 5’ | TGATCCTCCTCCTCCTGATCCTCCTCCTC<br>CTGATCCTCCTCCTCCCTTGTACAGCTCG<br>TCCATGCCGCCGGT |
| RS2328 | *mCherry* (with stop codon) RP with *HindIII* site at 5’ | CGCGAAGCTTTTACTTGTACAGCTCGTC<br>CATGCCGCC |
| RS2329 | *trxA* end region FP with *SacI* site at 5’ | GCGCGCGAGCTCCCTCGACGCTAACCTG<br>GCGTAAGGGAATTTCATG |
| RS2761 | *rho* (without start codon) FP with linker seq at 5’ | GGAGGAGGAGGATCAGGAGGAGGAGGA<br>TCAGGAGGAGGAGGATCAAATCTTACCG<br>AATTAAAGAATACGCCG |

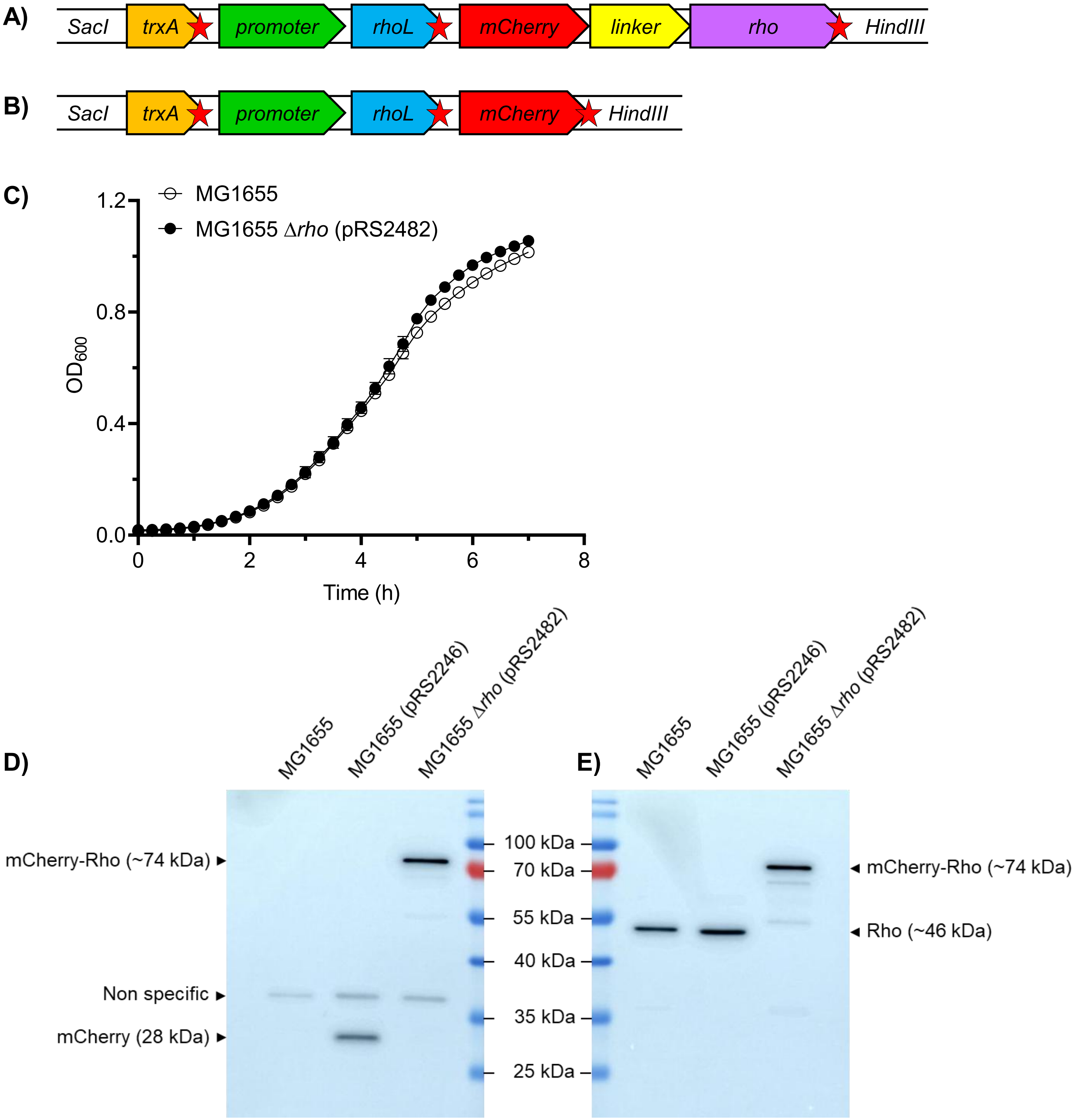


**Figure S1:** *Construction and validation of the mCherry-Rho fusion.* **(A)** Schematic of the pRS2482 insert. *mCherry* was fused to the N terminus of *rho* through a 45-bp linker encoding a flexible 15-residue peptide, $[GGGGS]_3$. The construct, which includes the *rho* promoter region including *rhoL* (*rho* leader peptide) and the last 22 bp of *trxA*, was cloned between the *SacI* and *HindIII* sites of the low-copy plasmid pCL1920. **(B)** Schematic of the control plasmid pRS2246, which expresses *mCherry* alone from the same promoter. In (A) and (B), red stars mark stop codons at the 3′ end of the indicated genes. **(C)** Growth profiles of wild-type MG1655 and MG1655 Δ*rho* carrying pRS2482 in LB at 37 °C. Points show the mean of three independent colonies, and error bars show the SEM. **(D, E)** Western blots of whole-cell lysates of MG1655, MG1655 carrying pRS2246 (free mCherry; chromosomal *rho* intact), and MG1655 Δ*rho* carrying pRS2482 (mCherry-Rho as the sole source of Rho). Cultures were grown to an $OD_{600}$ of ~0.4, and equal culture volumes were loaded. Separate blots were probed with anti-mCherry (D) and anti-Rho (E) antibodies. The anti-mCherry antibody detected free mCherry (~28 kDa) in the pRS2246 strain and mCherry-Rho (~74 kDa) in the pRS2482 strain. A non-specific band, present in all lanes, is marked. The anti-Rho antibody detected native Rho (~46 kDa) in MG1655 and in the pRS2246 strain, and mCherry-Rho (~74 kDa) in the Δ*rho*/pRS2482 strain. Molecular weight markers are shown.

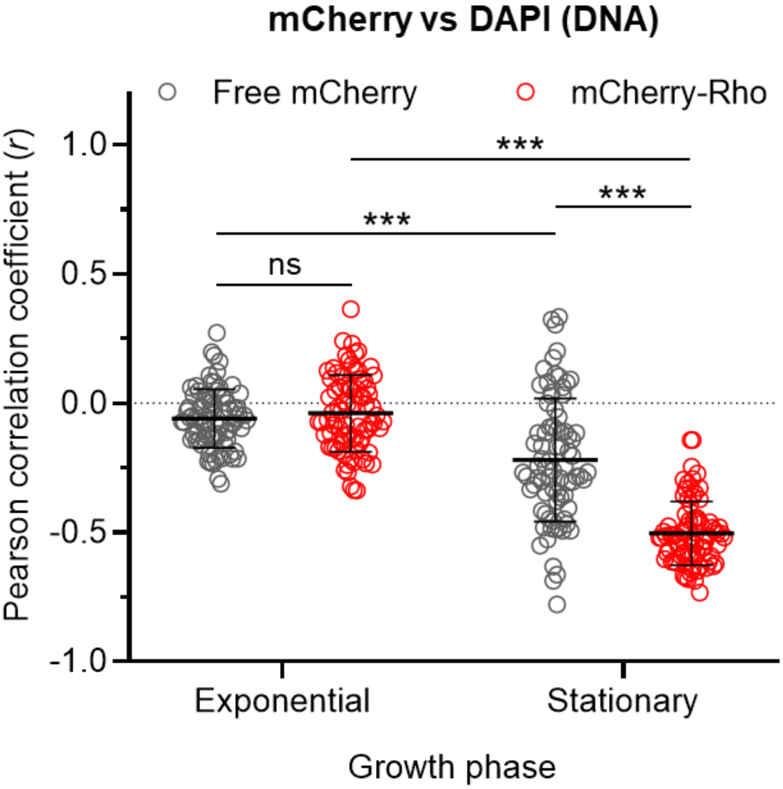


**Figure S2:** *Pearson’s correlation coefficient between mCherry and DAPI.* Pearson’s r between mCherry (free mCherry from pRS2246, or mCherry-Rho from pRS2482) and DAPI-stained DNA, calculated over pixels above background in both channels, for the cells analyzed in Fig. 1. Each dot is one cell (N = 80); lines and error bars show mean ± SD. *** $p < 0.001$; ns, not significant (two-tailed Welch’s t-test).

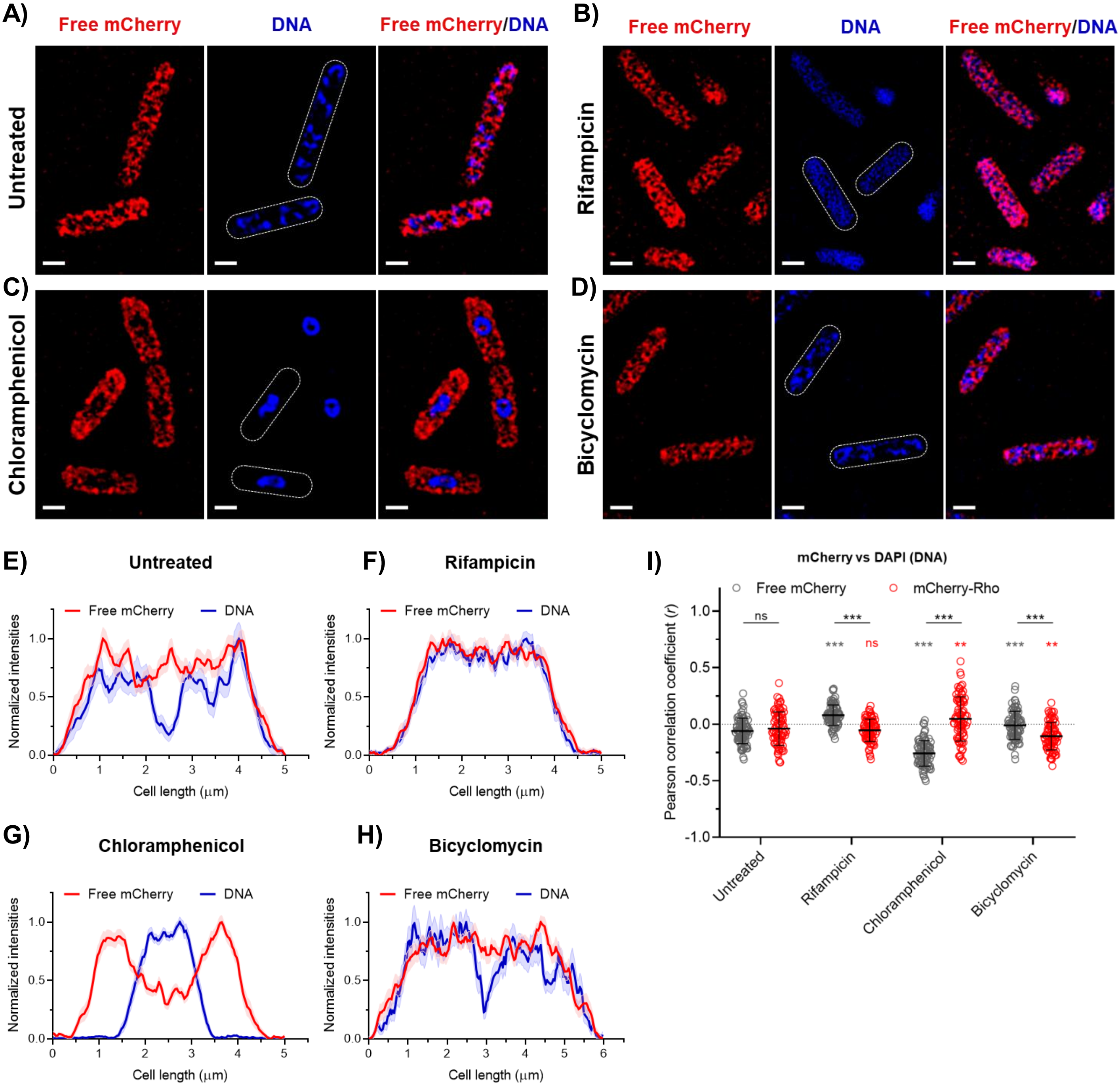


**Figure S3:** *Free mCherry under antibiotic treatment, and Pearson's correlation coefficients.* **(A-D)** Representative SIM images (single mid-plane) of fixed MG1655 cells carrying pRS2246 (free mCherry) in exponential phase ($OD_{600}$ ~0.4), untreated (A) or treated for 30 min with rifampicin (B), chloramphenicol (C), or bicyclomycin (D) at the concentrations given in Fig. 2. Free mCherry (red), DAPI-stained DNA (blue), and the merge are shown. Dotted lines indicate approximate cell boundaries and were drawn for illustration. Scale bars, 1 µm. Display ranges are identical across conditions. **(E-H)** Average intensity profiles of free mCherry and DAPI along the longitudinal axis of untreated (E), rifampicin-treated (F), chloramphenicol-treated (G), and bicyclomycin-treated (H) cells, prepared as in Fig. 2E-H (N = 40 cells per condition; mean ± SEM). **(I)** Pearson's correlation coefficient ($r$) between mCherry and DAPI for free mCherry (grey) and mCherry-Rho (red) in the cells analyzed in Fig. 2, calculated over pixels above background in both channels. Each dot is one cell (N = 80; lines and error bars show mean ± SD. Brackets compare free mCherry with mCherry-Rho under the same treatment, and grey and red symbols compare each treated group with the untreated group of the same construct. *** $p < 0.001$, ** $p < 0.01$; ns, not significant (two-tailed Welch's t-test). Representative images show different fields of view, whereas quantitative data for untreated exponential-phase cells are reproduced from Fig. 1 and Fig. S2.

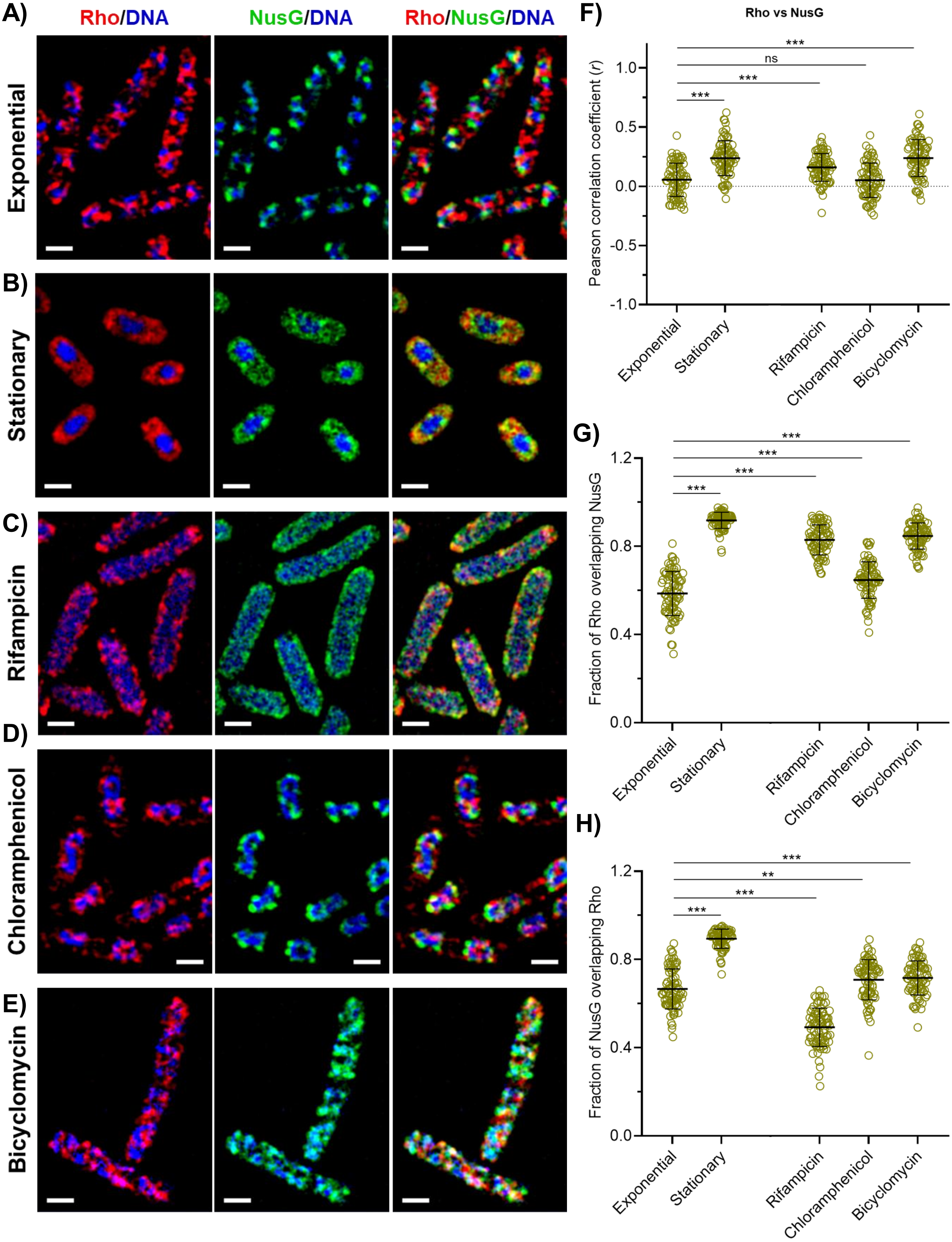

A)
Rho/DNA
NusG/DNA
Rho/NusG/DNA
Exponential
B)
Stationary
C)
Rifampicin
D)
Chloramphenicol
E)
Bicyclomycin
F)
Rho vs NusG
Pearson correlation coefficient (r)
1.0
0.5
0.0
-0.5
-1.0
***
ns
***
***
Exponential
Stationary
Rifampicin
Chloramphenicol
Bicyclomycin
G)
Fraction of Rho overlapping NusG
1.2
0.8
0.4
0.0
***
***
***
***
Exponential
Stationary
Rifampicin
Chloramphenicol
Bicyclomycin
H)
Fraction of NusG overlapping Rho
1.2
0.8
0.4
0.0
***
**
***
***
Exponential
Stationary
Rifampicin
Chloramphenicol
Bicyclomycin


**Figure S4**

**Figure S4:** *Overlap of mCherry-Rho and mNeonGreen-NusG with DNA, and quantification of their colocalization.* **(A-E)** Merged images of the cells shown in Fig. 3A-E, where the single channels are shown: Rho and DNA (left), NusG and DNA (middle), and Rho, NusG and DNA (right), for cells in exponential phase (A), in stationary phase (B), and in exponential phase treated with rifampicin (C), chloramphenicol (D), or bicyclomycin (E). mCherry-Rho (Rho), red; mNeonGreen-NusG (NusG), green; DAPI-stained DNA, blue. Scale bars, 1 µm. **(F-H)** Pearson's correlation coefficient (r; F), fraction of Rho signal overlapping NusG (G), and fraction of NusG signal overlapping Rho (H), calculated over pixels above background in both channels. Each dot is one cell ($N = 80$ per condition); lines and error bars show mean ± SD. Brackets compare each condition with exponential-phase cells. *** $p < 0.001$, ** $p < 0.01$; ns, not significant. Stationary-phase cells were harvested after 16 h, whereas antibiotics were applied to exponentially growing cells, and the gap on the x-axes separates these two kinds of condition.

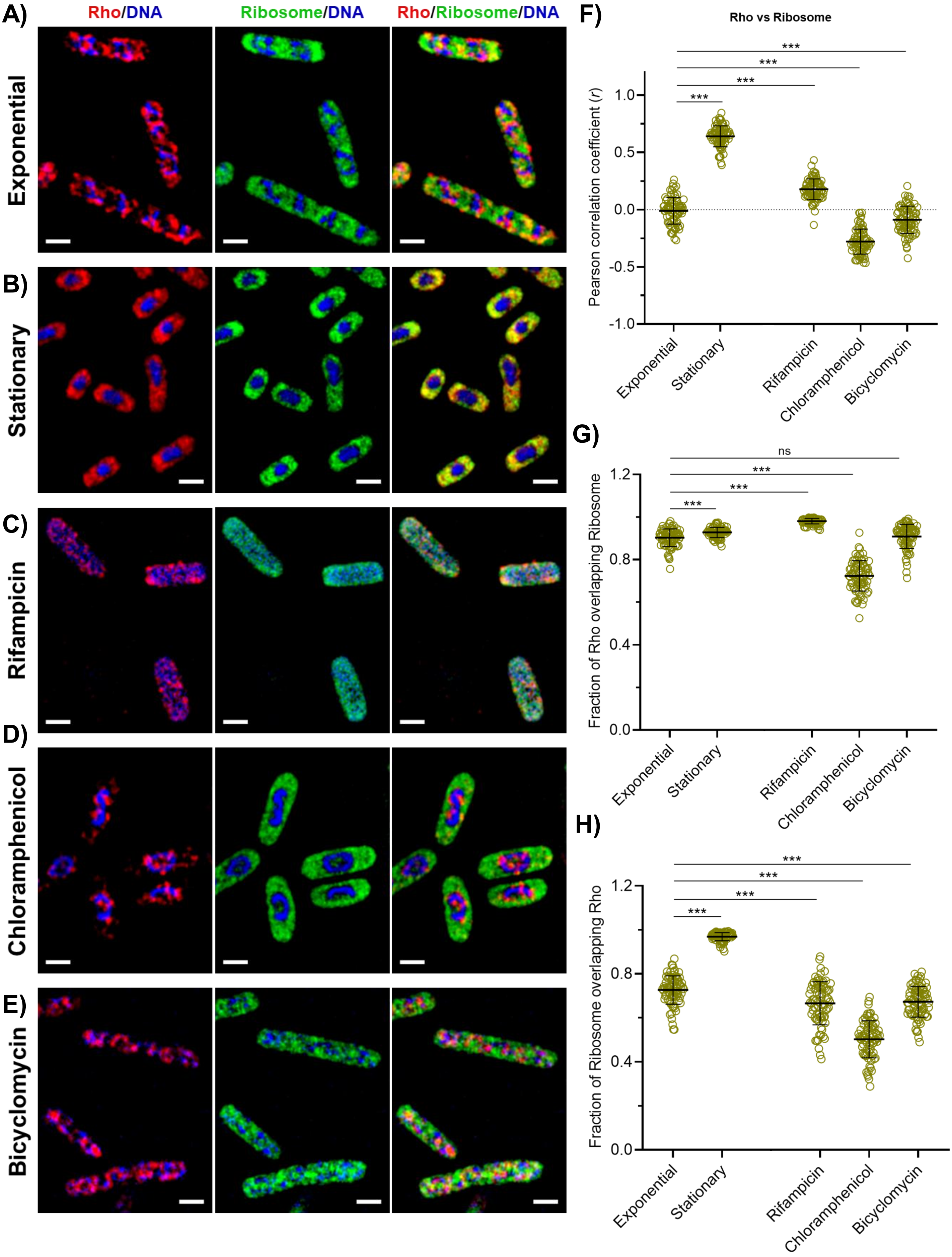

A)
Rho/DNA
Ribosome/DNA
Rho/Ribosome/DNA
Exponential
B)
Stationary
C)
Rifampicin
D)
Chloramphenicol
E)
Bicyclomycin
F)
Rho vs Ribosome
***
***
***
***
Pearson correlation coefficient (*r*)
1.0
0.5
0.0
-0.5
-1.0
Exponential
Stationary
Rifampicin
Chloramphenicol
Bicyclomycin
G)
ns
***
***
***
Fraction of Rho overlapping Ribosome
1.2
0.8
0.4
0.0
Exponential
Stationary
Rifampicin
Chloramphenicol
Bicyclomycin
H)
***
***
***
***
Fraction of Ribosome overlapping Rho
1.2
0.8
0.4
0.0
Exponential
Stationary
Rifampicin
Chloramphenicol
Bicyclomycin


**Figure S5**

**Figure S5:** *Overlap of mCherry-Rho and S2-YFP with DNA, and quantification of their colocalization.* **(A-E)** Merged images of the cells shown in Fig. 4A-E, where the single channels are shown: Rho and DNA (left), Ribosome and DNA (middle), and Rho, Ribosome and DNA (right), for cells in exponential phase (A), in stationary phase (B), and in exponential phase treated with rifampicin (C), chloramphenicol (D), or bicyclomycin (E). mCherry-Rho (Rho), red; S2-YFP (Ribosome), green; DAPI-stained DNA, blue. Scale bars, 1 µm. Display ranges are identical across conditions. **(F-H)** Pearson's correlation coefficient ($r$; F), fraction of Rho signal overlapping Ribosome (G), and fraction of Ribosome signal overlapping Rho (H), calculated over pixels above background in both channels. Each dot is one cell ($N = 80$ per condition); lines and error bars show mean ± SD. Brackets compare each condition with exponential-phase cells. *** $p < 0.001$; ns, not significant. Stationary-phase cells were harvested after 16 h, whereas antibiotics were applied to exponentially growing cells, and the gap on the x-axes separates these two kinds of condition.

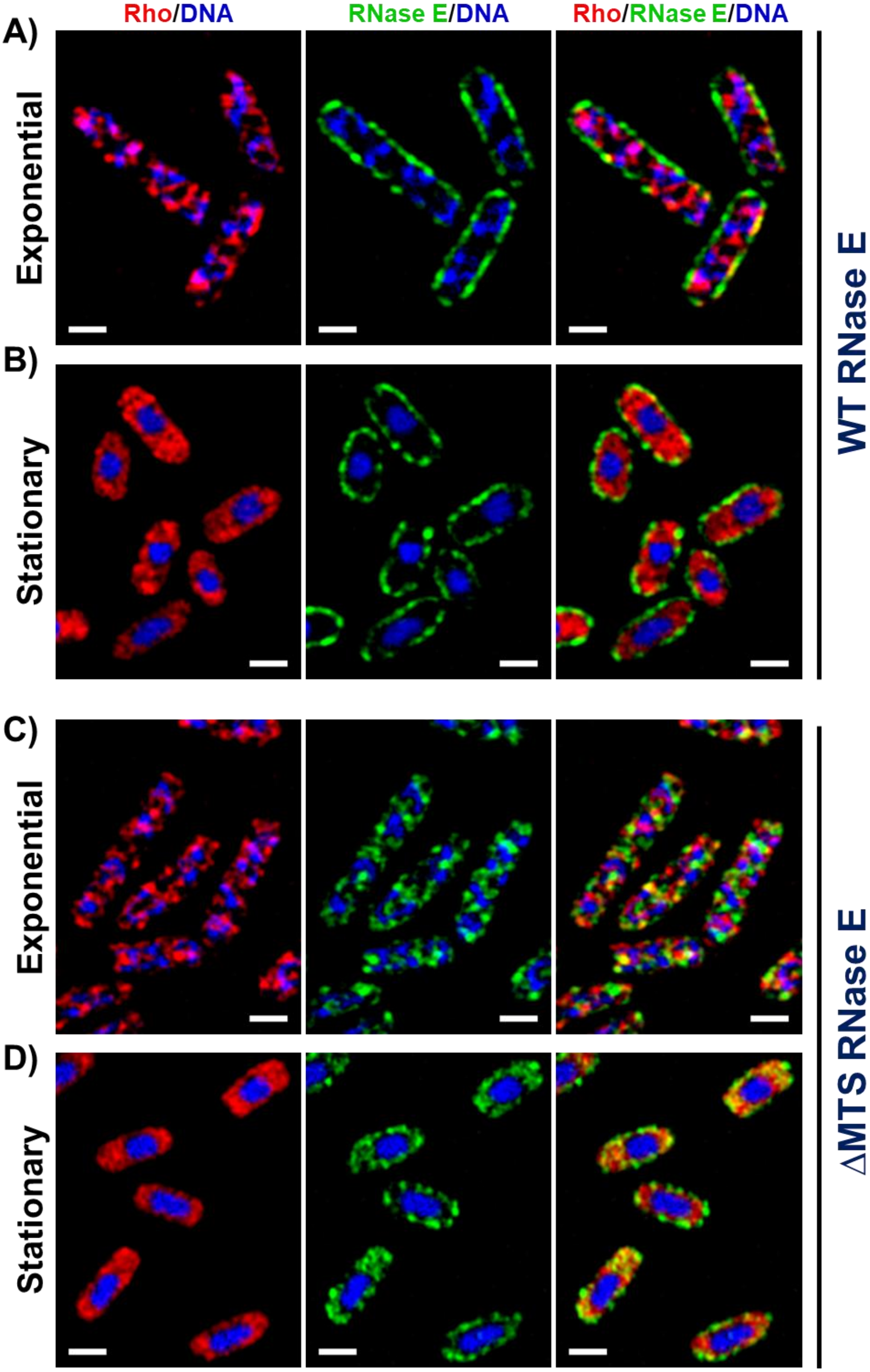


**Figure S6:** *Overlap of mCherry-Rho and RNase E-GFP with DNA.* Merged images of the cells shown in Fig. 5A-D: Rho and DNA (left), RNase E and DNA (middle), and Rho, RNase E and DNA (right). Cells express full-length RNase E-GFP (WT RNase E; A, B) or RNase E(ΔMTS)-GFP (ΔMTS RNase E; C, D) and are in exponential phase (A, C) or stationary phase (B, D). mCherry-Rho (Rho), red; RNase E-GFP (RNase E), green; DAPI-stained DNA, blue. Scale bars, 1 µm.

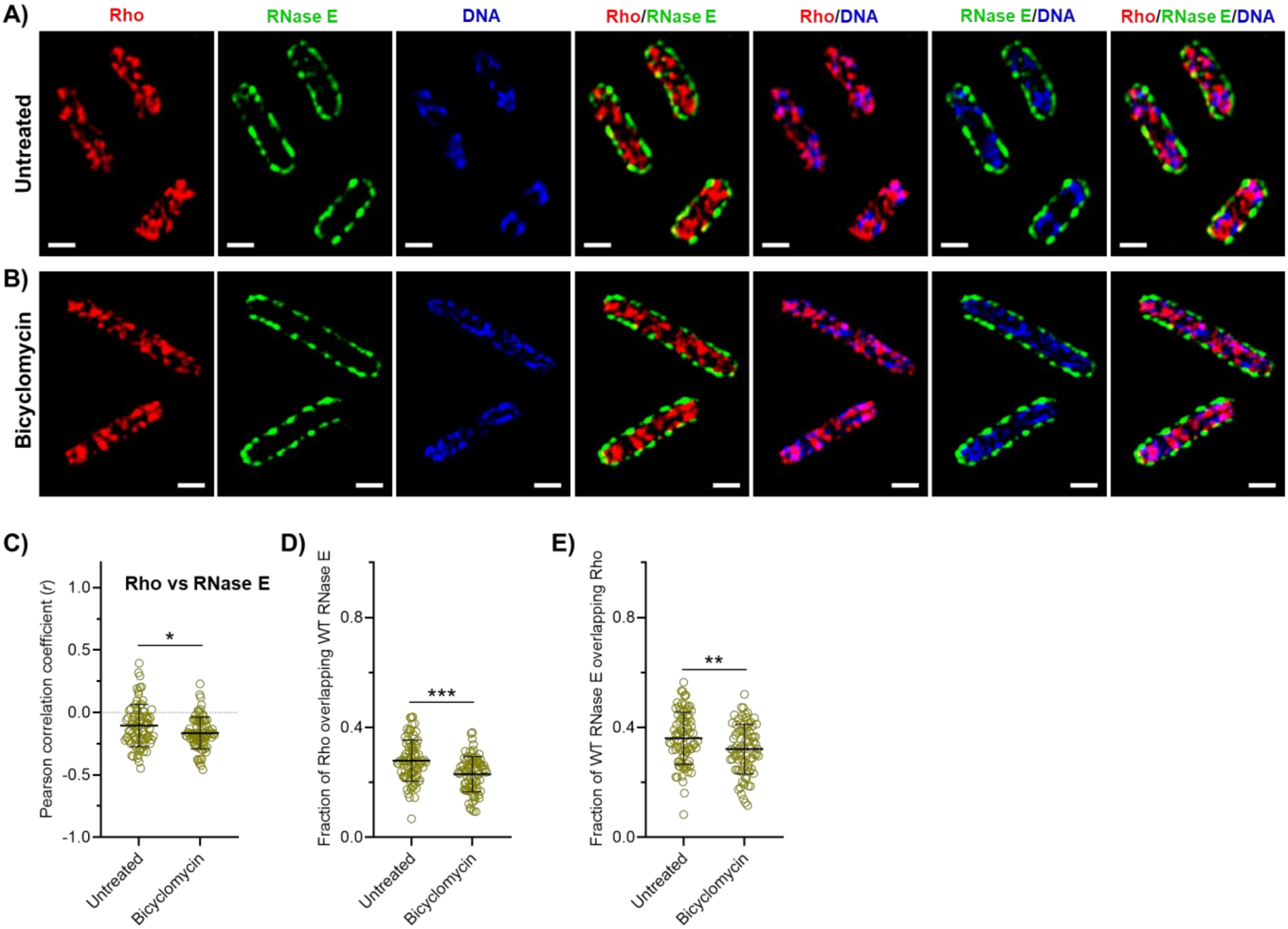


**Figure S7:** *Effect of bicyclomycin on mCherry-Rho and full-length RNase E.* **(A, B)** Representative SIM images (single mid-plane) of fixed NCM3416 *rne-gfp* Δ*rho* cells carrying pRS2482, in exponential phase ($OD_{600}$ ~0.4), untreated (A) or after 30 min at 37 °C with bicyclomycin (50 µg/ml; B). For each condition, the single channels and the merges are shown: mCherry-Rho (Rho; red), RNase E-GFP (RNase E; green), and DAPI-stained DNA (blue). Scale bars, 1 µm. **(C-E)** Pearson's correlation coefficient ($r$; C), fraction of Rho signal overlapping RNase E (D), and fraction of RNase E signal overlapping Rho (E), calculated over pixels above background in both channels. Each dot is one cell ($N = 80$ per condition); lines and error bars show mean ± SD. The untreated data are repeated from the exponential-phase, full-length RNase E data in Fig. 5E-G. * $p < 0.05$, ** $p < 0.01$, *** $p < 0.001$ (two-tailed Welch's t-test).
